# The Ehlers–Danlos Syndrome Mouse Biorepository: Generation, Molecular Modeling, Cryorecovery, and Global Access

**DOI:** 10.64898/2026.12.04.771484

**Authors:** Fu-Lei Tang, Prakrit Subba, Molly Griggs, Matt Huff, Amy Weintraub, Shallyn Dickson, Roman Fenner, Tayler Goectau, Maria Valencia Morales, Korinne Swanson, Baylee Westbury, Ellaree Estes, Molly Dickerson, Crystal Carpenter, Jan Guz, Kristi Helke, Brian Loizzi, Aimee Alston, Samantha Durham, Ranan Phookan, Sunil Patel, Russell A. Norris

## Abstract

The Ehlers–Danlos syndromes (EDS) are a heterogeneous group of heritable connective tissue disorders for which effective disease-modifying therapies remain largely unavailable. Despite established genetic etiologies for most subtypes, limited access to disease-relevant experimental models has hindered mechanistic discoveries and therapeutic development. Using CRISPR/Cas9-mediated genome editing, we established a biorepository of 27 independent mouse lines incorporating disease-associated variants representing 12 genetically defined EDS subtypes. All cryopreserved lines were successfully recovered, demonstrating the feasibility of long-term preservation and distribution. Comparative human and mouse molecular modeling identified predicted variant-specific alterations in protein stability, collagen organization, transcript integrity and RNA splicing, providing a framework for subsequent mechanistic investigations. These genetically defined models are freely available to the international research community through a dedicated web portal that has attracted 2,180 visitors from 45 countries. By removing financial and technical barriers to model development, this centralized resource aims to provide a unique opportunity to expand investigator participation, identify shared and subtype-specific mechanisms of connective tissue pathology, and facilitate preclinical evaluation of therapeutic interventions for a historically underserved patient population.

**Summary Statement:** A centralized, freely accessible collection of patient-variant mouse models provides a standardized experimental foundation for understanding disease mechanisms and advancing therapeutic discovery across rare forms of Ehlers–Danlos syndrome.

## Introduction

The Ehlers–Danlos syndromes (EDS) are a heterogeneous group of 14 clinically recognized heritable connective-tissue conditions with diverse involvement of fibrillar collagens, collagen processing, extracellular matrix organization, glycosaminoglycan biosynthesis, and complement-associated proteins. The 14 EDS subtypes that are currently recognized include: classical EDS (cEDS), cardiac-valvular EDS (cvEDS), vascular EDS (vEDS), arthrochalasia EDS (aEDS), myopathic EDS (mEDS), classical-like EDS (clEDS), classical-like EDS type 2 (AEBP1-related EDS), dermatosparaxis EDS (dEDS), kyphoscoliotic EDS (kEDS), brittle cornea syndrome (BCS), spondylodysplastic EDS (spEDS), musculocontractural EDS (mcEDS), periodontal EDS (pEDS), and hypermobile EDS (hEDS) ^1–4^. Phenotypic heterogeneity is the rule, but each of the subtypes do overlap in some aspects of connective tissue biology including tissue fragility.

The molecular etiology of nearly all EDS subtypes has been established, with disease-associated variants affecting several interconnected biological pathways. These include fibrillar and fibril-associated collagens (*COL1A1, COL1A2, COL3A1, COL5A1,* and *COL12A1*); collagen processing, modification, and folding (*ADAMTS2, PLOD1,* and *FKBP14*); extracellular matrix organization (*TNXB* and *AEBP1*); glycosaminoglycan biosynthesis (*B4GALT7, B3GALT6, DSE,* and *CHST14*); transcriptional regulation (*ZNF469* and *PRDM5*); and complement-associated pathways (*C1R* and *C1S*). More recently, rare and low frequency variants in the *KLK* gene family, encoding secreted serine proteases, have been implicated in hEDS, although the broader genetic architecture of hEDS remains incompletely understood ^4,5^. Even when the causal gene is known, phenotype cannot be reliably inferred from gene identity alone: missense, truncating, splice-altering, and dosage-sensitive alleles can affect protein abundance or activity through distinct mechanisms. Experimental models carrying patient-associated variants offer an opportunity to compare these mechanisms under controlled genetic and environmental conditions. Yet establishing multiple precision-edited lines, documenting germline transmission, and maintaining breeding colonies remain expensive and technically demanding. An accessible cryopreserved repository can reduce the initial burden for researchers whose expertise lies in biomechanics, imaging, neurobiology, connective tissue biology, or other areas relevant to EDS.

Despite a substantial international community of physicians and scientists investigating connective tissue biology and disease in general, comparatively paucity of research attention has been directed towards the Ehlers–Danlos syndromes, particularly across the diverse molecularly defined rare subtypes. This disparity has contributed to persistent gaps in clinical and societal awareness of the condition, understanding of disease mechanisms, genotype–phenotype relationships, and potential therapeutic targets. One important barrier to progress is the limited availability of experimental models, which restricts mechanistic investigation and may discourage investigators without established EDS research programs from entering the field. Compounding this challenge, the traditional academic research structure often encourages progressive specialization, from early scientific training through the establishment of independent research programs. This career-long emphasis on maintaining a focused research trajectory can and does inadvertently discourage scientific curiosity, limit interdisciplinary exploration, and creates barriers to pursuing emerging research areas outside an investigator’s established expertise. Consequently, fields such as EDS, which would benefit greatly from diverse scientific perspectives and innovative approaches, may struggle to attract new investigators and expand their research communities.

To address this unmet need, we describe herein a coordinated production pipeline, founder-level screening, germline propagation, preservation and recovery of a series of disease-associated EDS alleles. We also incorporate exploratory molecular modeling to prioritize testable mechanisms and website engagement data to characterize early awareness of the resource. By reducing financial and logistical barriers to accessing disease-relevant models, we aim to encourage broader participation from the international research community, facilitate interdisciplinary collaborations, and accelerate fundamental discoveries that can ultimately inform therapeutic development for individuals living with rare forms EDS.

## Results

### Selection of Patient-Associated Variants Representing the Molecular Diversity of EDS

To establish a genetically representative repository of mouse models encompassing the molecular diversity of EDS, we conducted a systematic review of publicly available human variant databases, including ClinVar ^6^, together with published clinical and genetic studies. Candidate variants associated with individual EDS subtypes were identified and prioritized according to four principal criteria: (1) established pathogenicity in affected individuals, including disease-associated missense, nonsense, or frameshift variants; (2) recurrence in multiple unrelated individuals or families, providing additional evidence of disease association; (3) evolutionary conservation of the affected amino acid residue between human and mouse orthologs, supporting the biological relevance of the corresponding murine variant; and (4) predicted functional consequences affecting protein structure, stability, activity, expression, or RNA splicing. We selected more than one allele for certain genes (including COL5A1 and the type I collagen arthrochalasia genes) to permit future within-pathway and variant-specific comparisons. **Fig. 1** links the selected patient variants to the orthologous mouse alleles, EDS diagnosis, estimated prevalence, inheritance pattern, and mouse strain nomenclature. Following prioritization, selected variants were advanced through the mouse model development pipeline outlined in **Fig. 2**. Detailed reference transcript accessions, human–mouse sequence alignments, CRISPR guide RNA and donor template sequences, PCR genotyping and Sanger sequence validation data are provided in the supplementary materials (**Figs. S1–S17**). Although comprehensive phenotypic characterization was beyond the scope of this study, several notable macroscopic abnormalities were observed during the generation and maintenance of these animal models and are briefly documented in **Fig. S18**. Following successful genome editing and confirmation of germline transmission through at least the F1 generation, sperm from each established founder-derived line were cryopreserved to ensure long-term preservation and accessibility of the resource. To validate the integrity of the cryopreserved biospecimens and the feasibility of recovering individual mouse strains, rederivation was attempted for all archived lines. All cryopreserved lines were successfully rederived, demonstrating the reliability of the biorepository and its capacity to support future distribution to the research community. **Fig. 3** lists the subtype of EDS, allele, nomenclature, number of current straws that are frozen down for each line, the fertilization rate, and if liveborn heterozygotes were able to be recovered. One notable exception to successful line establishment was the classical EDS-associated variant (*Col5a1^G1489R/+^*), for which attempts to recover viable sperm were unsuccessful, precluding cryopreservation and subsequent propagation of this line.

**Figure 1.**
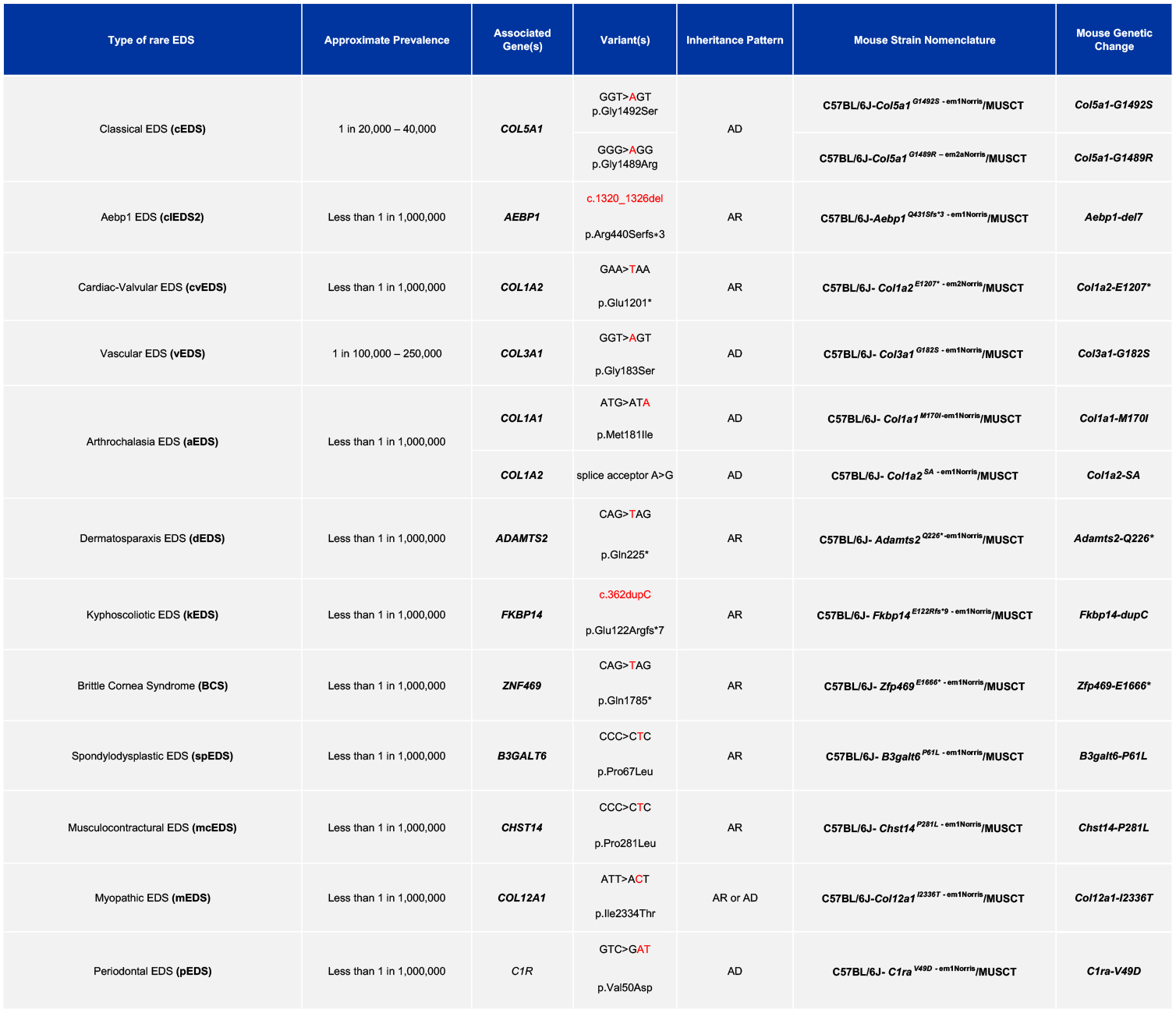
Selection of patient-associated genetic variants for the generation of rare Ehlers–Danlos syndrome mouse models. Patient-associated variants were selected to represent the genetic and molecular diversity of rare forms of Ehlers–Danlos syndrome (EDS). The table summarizes EDS subtype, estimated disease prevalence, associated human gene, nucleotide and protein alterations, inheritance pattern, corresponding mouse strain nomenclature and engineered mouse genetic alteration. Variants were introduced into orthologous mouse loci on a uniform C57BL/6J genetic background. Human gene symbols are indicated in uppercase, and mouse gene symbols are indicated in sentence case. Red lettering denotes targeted nucleotide alterations. AD, autosomal dominant; AR, autosomal recessive; *, premature termination codon.

**Figure 2.**
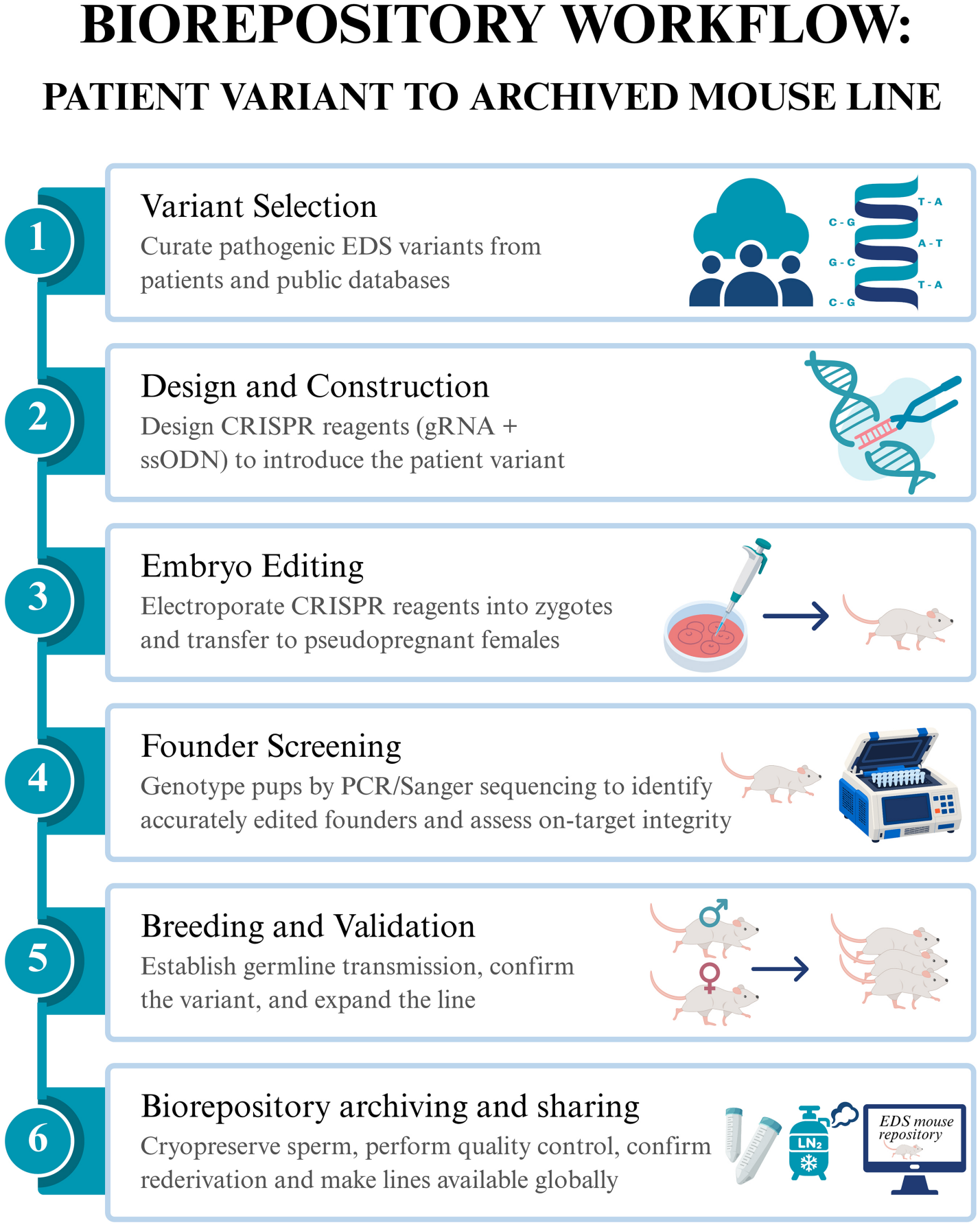
Standardized workflow for the generation, validation, preservation and distribution of patient-variant Ehlers–Danlos syndrome mouse models. Pathogenic variants associated with Ehlers–Danlos syndrome (EDS) were curated from affected individuals, published literature and publicly available genetic databases (step 1). Genome-editing reagents were designed to introduce corresponding variants into orthologous mouse loci (step 2). CRISPR/Cas9 reagents were introduced into mouse zygotes, followed by embryo transfer into pseudopregnant females (step 3). Founder animals were screened using PCR and Sanger sequencing to confirm the intended genetic alterations (step 4). Selected founders were bred to establish germline transmission and generate genetically validated independent mouse lines (step 5). Sperm was cryopreserved, subjected to quality control and used for mouse line rederivation to establish a centralized biorepository for international distribution (step 6). gRNA, guide RNA; ssODN, single-stranded oligodeoxynucleotide; PCR, polymerase chain reaction; LN₂, liquid nitrogen.

**Figure 3.**
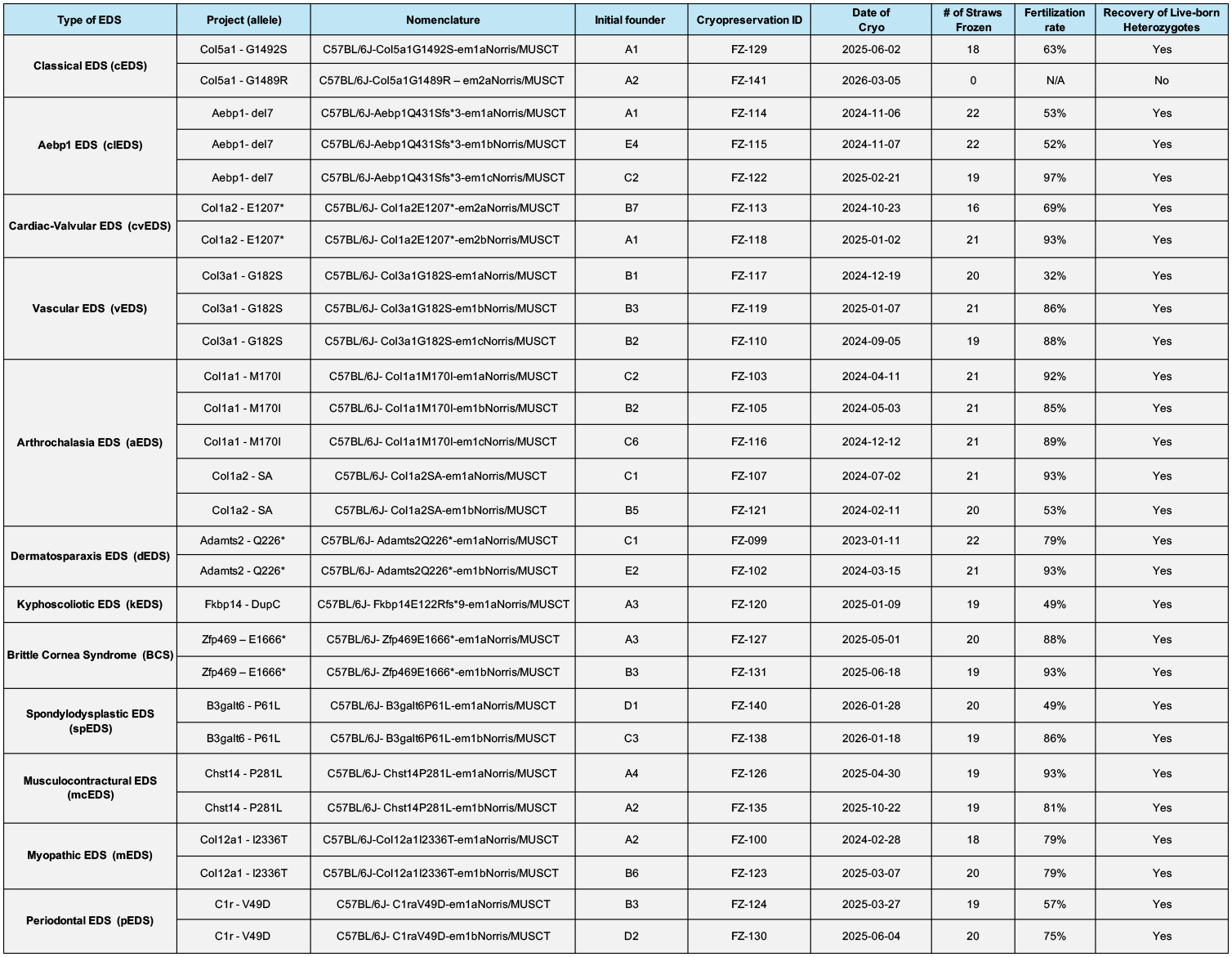
Cryopreservation and experimental recovery of genetically engineered Ehlers–Danlos syndrome mouse lines. The table summarizes founder-derived mouse lines generated for the rare Ehlers–Danlos syndrome (EDS) biorepository, including disease subtype, engineered allele, strain nomenclature, founder identification, cryopreservation identification number, date of cryopreservation, number of archived sperm straws, in vitro fertilization efficiency and successful recovery of live-born heterozygous offspring. All successfully cryopreserved lines yielded live-born heterozygous offspring, demonstrating the feasibility of model recovery and subsequent distribution. The *Col5a1* G1489R line could not be successfully cryopreserved because viable sperm was not recovered. N/A, not applicable.

To investigate the potential molecular consequences of the EDS-associated variants represented within the mouse biorepository, we performed computational analyses of 12 selected alleles (**Fig. 4**). Given the molecular and structural diversity of the affected proteins, analyses were stratified according to four principal variant classes: missense substitutions within folded protein domains (n = 4), glycine substitutions within collagen triple-helical regions (n = 2), premature termination or frameshift variants (n = 4), and splice-associated variants (n = 2). Where applicable, parallel analyses of human and murine orthologs were performed to determine whether the predicted molecular consequences were conserved between species. Structural and energetic analyses of missense variants in *C1R*, *CHST14*, *B3GALT6*, and *COL12A1* revealed a consistent direction of predicted protein destabilization (**Fig. 4**). FoldX calculations of the human C1R p.Val50Asp (**Fig. S19**), CHST14 p.Pro281Leu (**Fig. S20**), B3GALT6 p.Pro67Leu (**Fig. S21**), and COL12A1 p.Ile2334Thr (**Fig. S22**) substitutions yielded predicted changes in folding free energy (ΔΔG) of +4.56, +5.47, +1.86, and +1.41 kcal/mol, respectively ^7^. Comparable directional changes were observed in the corresponding murine CHST14 (+4.48 kcal/mol), B3GALT6 (+2.17 kcal/mol), and COL12A1 (+1.35 kcal/mol) variant protein models. Independent energetic analyses of C1R using PyRosetta ^8^ similarly yielded unfavorable scores in both human (9.80) and murine (10.93) protein models. Examination of the local structural environments revealed that the C1R p.Val50Asp substitution introduced a charged residue into a buried hydrophobic region of the CUB1 domain, whereas the CHST14 p.Pro281Leu substitution localized to a tightly packed region adjacent to the PAPS-binding site. Modeling of the COL12A1 p.Ile2334Thr substitution revealed a predicted reduction in intermolecular contacts within the fourth von Willebrand factor A (vWA) domain. Collectively, these analyses identified conserved structural vulnerabilities across human and murine orthologs and predicted alterations in local protein stability and conformation (**Fig. 4, Fig. S19-S22**).

**Figure 4.**
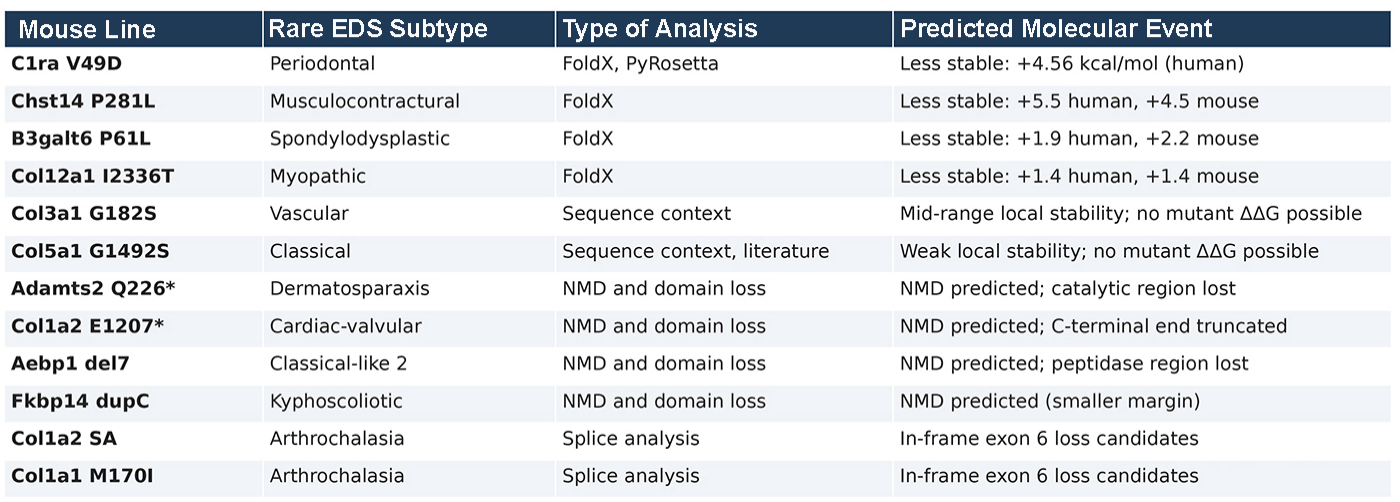
Computational predictions of the molecular consequences of patient-associated variants represented in the Ehlers–Danlos syndrome mouse biorepository. Twelve engineered alleles were evaluated using computational approaches appropriate to their respective variant classes. FoldX and PyRosetta analyses were used to predict the effects of selected missense substitutions on protein structural stability. Collagen glycine substitutions were evaluated within their triple-helical sequence contexts. Premature termination and frameshift variants were assessed for predicted nonsense-mediated messenger RNA decay and potential protein domain loss, whereas splice-associated variants were evaluated for predicted alterations in exon utilization. Human and mouse orthologs were compared where applicable. Positive changes in folding free energy indicate predicted reductions in protein stability. EDS, Ehlers–Danlos syndrome; NMD, nonsense-mediated messenger RNA decay; ΔΔG, predicted change in folding free energy; SA, splice acceptor; *, premature termination codon.

In contrast to missense variants within folded protein domains, the COL3A1 p.Gly183Ser and COL5A1 p.Gly1492Ser substitutions localized to conserved glycine residues within the characteristic Gly-X-Y repeats of fibrillar collagens (**Fig. 4**). Given the dependence of collagen structural stability on interactions among three polypeptide chains, these variants were evaluated within the context of their native triple-helical sequences rather than through single-chain energetic calculations ^9–11^. Sequence-based stability profiling positioned COL3A1 Gly183 within a region of intermediate predicted stability, adjacent to a region of reduced stability, whereas COL5A1 Gly1492 localized to a comparatively lower-stability region of the type V collagen triple helix. The localization of these substitutions to structurally required glycine residues identifies potential sites of disruption to collagen folding, triple-helix assembly, and subsequent fibril organization.

Transcript-based analyses of the *Adamts2*-Q226*, *Col1a2*-E1207*, *Aebp1*-del7, and *Fkbp14*-dupC alleles identified premature termination codons positioned sufficiently upstream of the final exon–exon junction to predict susceptibility to nonsense-mediated decay (NMD) (**Fig. 4**) ^12^. Across the four modeled human transcripts, premature termination codons were located between 94 and 2,503 nucleotides upstream of the final exon–exon junction, with comparable predictions obtained for the corresponding murine transcripts. In the event that these transcripts escape NMD, translation is predicted to generate truncated proteins lacking distinct functional domains. Specifically, the ADAMTS2 truncation is predicted to eliminate the catalytic and several downstream regulatory domains, whereas truncation of COL1A2 is predicted to disrupt the C-terminal propeptide region. The AEBP1 frameshift is predicted to eliminate the peptidase M14 domain and associated C-terminal regions, while the FKBP14 frameshift is predicted to disrupt a portion of the peptidyl-prolyl isomerase domain, both EF-hand domains, and the endoplasmic reticulum retention motif. Despite affecting proteins with distinct biological functions, all four variants were predicted to reduce the availability of full-length functional protein through transcript degradation and/or premature termination of translation (**Fig. 4**).

Analysis of the arthrochalasia EDS-associated *Col1a2* splice-acceptor and *Col1a1* exon-boundary variants identified potential alterations in exon 6 processing ^13,14^. Sequence analysis demonstrated conservation of the canonical splice donor and acceptor regions between human and mouse transcripts. Simulated alterations in exon utilization predicted that complete exon 6 skipping would result in the in-frame deletion of 18–24 amino acids, whereas utilization of an adjacent candidate cryptic splice site would result in the deletion of five amino acids. Both outcomes are predicted to disrupt portions of the amino-terminal procollagen processing region while preserving the downstream translational reading frame (**Fig. 4**).

Together, these computational analyses identified four distinct molecular mechanisms through which EDS-associated genetic variants may alter protein function: reduced conformational stability, disruption of collagen triple-helical organization, premature termination and transcript degradation, and altered procollagen processing through aberrant splicing. The directional concordance of predictions between human and murine orthologs, where evaluated, provides additional rationale for the generation and utilization of these genetically engineered mouse models. Although these predictions remain to be experimentally validated, they establish a molecular framework for the functional characterization of individual strains and for investigating convergent mechanisms of connective tissue pathology across genetically distinct EDS subtypes.

Following establishment of the biorepository containing cryopreserved sperm representing 12 rare EDS subtypes, we sought to facilitate broad access to these models by the international research community. To this end, we developed a dedicated web portal through which investigators could explore available models and register their interest in obtaining specific strains. The portal also provided a mechanism to assess global awareness of and interest in this resource. The website has received 2,180 visitors from 45 countries, demonstrating substantial international engagement and highlighting the potential of this resource to facilitate collaborative research and accelerate discoveries across the rare EDS field (**Fig. 5**).

**Figure 5.**
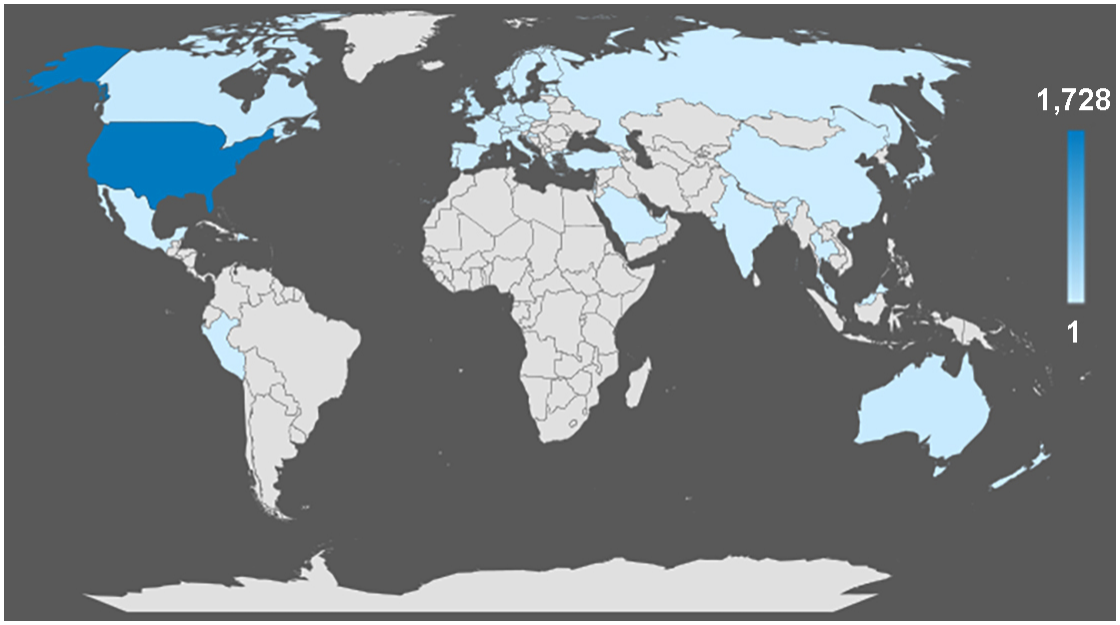
International reach of the Ehlers–Danlos syndrome mouse biorepository web portal. Geographic distribution of visitors to the dedicated web portal established to facilitate awareness of, and access to, genetically engineered Ehlers–Danlos syndrome mouse models (https://www.thenorrislab.com/mice). The portal received 2,180 visitors from 45 countries, illustrating the international reach of the resource. Blue shading indicates the number of visitors by country, with darker shading representing greater visitation and gray indicating countries without recorded visitors. The color scale ranges from 1 to 1,728 visitors.

## Discussion

The purpose of this research is to establish a centralized patient-variant Ehlers–Danlos syndrome (EDS) mouse biorepository intended to expand the scientific community investigating rare forms of EDS and accelerate the development of meaningful therapeutic interventions. Although the genetic etiologies of rare EDS subtypes have been established, these discoveries have not translated, in most cases, to significant advancement in our understanding of disease mechanisms, progression, or treatment ^13,15^. A major challenge confronting rare disease research is the limited number of investigators dedicated to individual conditions, compounded by the financial and technical barriers associated with establishing disease-relevant experimental models. By making these resources freely available to the international research community, we seek to lower these barriers and encourage investigators who might not otherwise have considered incorporating EDS into their research programs. The considerable scientific impact of centralized resources such as the International Mouse Phenotyping Consortium, whose models and datasets have contributed to thousands of scientific publications, demonstrates how shared experimental resources can amplify discovery well beyond the capabilities of the laboratories that originally generated them ^16–19^. We envision a similar, disease-focused opportunity for the rare EDS community.

The potential for expanding the EDS research community is already supported by the international reach of this initiative. As of October 29^th^, 2026, our biorepository web portal had received 2,180 visitors from 45 countries, demonstrating substantial global awareness of this resource. Although website engagement does not necessarily translate into model acquisition or the establishment of new research programs, the geographic breadth of this engagement is encouraging. Many investigators with expertise in ECM biology, biomechanics, developmental biology, immunology, neuroscience, cardiovascular biology, and tissue regeneration are well positioned to address fundamental questions relevant to EDS. Providing these investigators with access to genetically defined experimental models creates opportunities for interdisciplinary discoveries and collaborations that may not otherwise have been possible. Indeed, some of the most consequential advances in EDS research may emerge from laboratories that have not historically studied these disorders.

An important distinction of this biorepository is its emphasis on modeling variants identified in affected individuals rather than relying exclusively on conventional gene knockout strategies. Patient-associated variants likely confer distinct molecular consequences, including haploinsufficiency, dominant-negative effects, altered protein processing, or changes in biological activity. Understanding these mechanisms is particularly important for disorders of the ECM, where disruptions in protein assembly and organization can have profound consequences for tissue development and homeostasis ^20^. Furthermore, the availability of genetically distinct EDS models on a uniform genetic background, as is the case for these mice, provides an opportunity to identify both subtype-specific and convergent mechanisms of disease. As an additional starting point for comparisons, we recently reported a detailed analysis of the dermatological phenotype in the Dermatosparaxis EDS subtype *Adamts2^Q226*/+^* mouse^21^. Despite their distinct genetic origins, many EDS subtypes share clinical manifestations, suggesting that common downstream pathological pathways may exist. Identifying such pathways could provide a biological rationale for developing therapeutic interventions with applicability across multiple EDS subtypes. This opportunity is particularly relevant given the considerable challenges associated with therapeutic development for rare and ultra-rare disorders, including limited commercial incentives, small patient populations, poorly defined natural histories, and difficulties establishing clinically meaningful outcome measures ^22,23^. The availability of patient-variant animal models provides an experimental foundation for identifying therapeutic targets, evaluating drug repurposing opportunities, developing biomarkers, and testing emerging gene- and RNA-based therapies. Moreover, given the increasingly recognized role of the ECM in regulating cellular signaling, immune responses, tissue repair, and organ function^3,4,20,24–28^, these models may yield discoveries that extend well beyond EDS and inform our understanding of more common human diseases.

The primary objective of this study was to establish and preserve these resources rather than comprehensively characterize the phenotypic consequences of each variant. Accordingly, the extent to which individual strains recapitulate human disease and the molecular consequences of the engineered variants will require systematic experimental investigation. We anticipate that the scientific value of this collection will increase substantially as investigators with complementary expertise characterize individual strains and integrate their findings with human genetic, clinical, and molecular datasets. Sharing these findings across laboratories will undoubtedly facilitate reproducibility, reduce unnecessary duplication of research efforts and animal model generation, and establish a collective foundation of knowledge for rare EDS. Perhaps most importantly, this initiative reflects our continued commitment to an underserved patient community for whom a molecular diagnosis frequently provides clarity but few therapeutic options. The rarity of a disease should neither diminish its scientific importance nor limit the opportunities available to affected individuals to benefit from advances in biomedical research. By providing these resources free of charge, we hope to attract new investigators, stimulate international collaborations, encourage additional investment, and foster the development of research programs dedicated to rare EDS subtypes. Ultimately, the success of this biorepository should not be measured by the number of animal models generated or manuscripts published, but by the discoveries it enables and their potential to meaningfully improve the lives of individuals and families affected by these conditions.

## Materials & Methods

### Mouse Strains and Ethics Statement

C57BL/6J mice (Strain 000664) and CD1-Elite mice (Strain CD1-E) were ordered from the Jackson laboratory and Charles River Laboratories, respectively. All mice were housed in individually ventilated cages at 20-22°C under a 12-h light/dark cycle in the Division of Laboratory Animal Resources at the Medical University of South Carolina (MUSC). Animals were maintained in accordance with institutional and national guidelines for animal experiments. All animal studies were conducted in accordance with protocol AUP-26-02 and IACUC-2018-00419, which were approved by the MUSC Institutional Animal Care and Use Committee. Mouse strain nomenclature was based on the guidelines of Mouse Genome Informatics (MGI)^29^. All strains generated were designated under the institutional identifier “Norris/MUSCT” with unique allele designations as detailed in **Fig. 1**. These mouse strains will be shared with the research community upon request through https://www.thenorrislab.com/mice. In this study, G0 refers to genome-edited founders, G1 refers to offspring produced by crossing G0 founders with WT C57BL/6J mice, and G2 refers to offspring recovered from cryopreserved G1 sperm.

### CRISPR Guide RNA and Donor Template Design

Patient-associated genetic variants were mapped to their orthologous *Mus musculus* loci based on amino acid position and conservation of the surrounding protein sequences between human and mouse orthologs. Single-guide RNAs (sgRNAs) were designed using CRISPOR^30^. Approximately 100 bp of mouse genomic sequence centered on the target variant was submitted to CRISPOR using the *Mus musculus* reference genome (UCSC June 2020, GRCm39/mm39) and the 20-bp NGG SpCas9 protospacer-adjacent motif (PAM) configuration. Candidate sgRNAs were prioritized based on minimal predicted genome-wide off-target activity, high predicted on-target cleavage efficiency, and proximity of the Cas9 cleavage site to the intended mutation. All sgRNAs were chemically synthesized by Synthego (Redwood City, CA, USA) and incorporated standard chemical modifications, including 2′-O-methyl (2′-OMe) and phosphorothioate (PS) backbone modifications at the three terminal nucleotides of both the 5′ and 3′ ends. Single-stranded oligodeoxynucleotide (ssODN) donor templates were designed to introduce the desired sequence alterations through homology-directed repair. Each donor contained the intended variant flanked by 40–60 bp homology arms surrounding the Cas9 cleavage site. Whenever feasible, the intended edit was positioned near the center of the donor template to facilitate precise genome editing. Synonymous substitutions were incorporated into the PAM or PAM-proximal protospacer sequence, where possible, to prevent Cas9-mediated re-cleavage of the edited allele. Potential effects of donor-introduced sequence changes on RNA splicing were evaluated using UniSplicer^31^. For patient-associated small insertions or deletions (indels), ssODN donors were designed to reproduce the corresponding sequence alteration, including any resulting frameshift, at the orthologous mouse locus. All ssODNs were synthesized by Integrated DNA Technologies (IDT; Coralville, IA, USA) using the 4 nmol Ultramer™ DNA Oligo synthesis service. A complete list of sgRNA sequences, ssODN donor templates, and corresponding genomic targets is provided in **Fig. S1**.

### Mouse Embryos Electroporation

Six- to eight-week-old C57BL/6J female mice were superovulated by intraperitoneal injection of 10 IU pregnant mare serum gonadotropin (PMSG; ProSpec), followed by 10 IU human chorionic gonadotropin (hCG; Sigma) 44-46 hours later. Superovulated females were mated with adult stud males overnight. The next morning, vaginal plugs were checked and females were euthanized by CO_2_ overdose followed by cervical dislocation. Oviducts were dissected, and the oocyte clutch was released by puncturing the ampulla with microdissecting forceps under a stereomicroscope. The cumulus–oocyte complexes were incubated in M2 medium containing hyaluronidase (300 μg/mL; Sigma) until cumulus cells were fully detached. Zygotes were collected and washed three times in M2 medium to remove residual cumulus cells. Pronuclear-stage zygotes were kept in KSOM medium (Sigma) in a CO_2_ incubator (5% CO2, 37°C) until electroporation. For CRISPR-mediated genome editing, the sgRNA was mixed with Cas9 protein (QB3 MacroLab, UC Berkeley) and incubated at 37°C for 7 min to assemble the sgRNA/Cas9 ribonucleoprotein (RNP) complex (final concentration: 0.6 μM Cas9, 0.6 μM sgRNA). The RNP complex was then combined with 6 μM ssODN in Opti-MEM medium (Thermo Fisher Scientific) and delivered into single-cell zygotes by electroporation using 5 mm cuvettes and a NEPA21 Super Electroporator (Nepa Gene Co.). Briefly, a glass chamber with platinum plate electrodes (CUY520P5; Nepa Gene Co.) was filled with 45-50μL of CRISPR reagents, and 45–90 zygotes were transferred into the electrode chamber without direct contact with the electrodes. Impedance was measured and kept between 0.48 and 0.52 kΩ by adjusting the liquid volume. Electroporation was delivered in two sequential pulse series: a poring pulse to generate transient pores in the zona pellucida (200 V, 1 ms pulse width, 50 ms interval, 4 pulses), followed by a transfer pulse to facilitate intracellular RNP + ssODN entry (20 V, 50 ms pulse width, 50 ms interval, ±5 pulses, 40% attenuation rate). Following electroporation, zygotes were transferred to KSOM medium and cultured in a CO_2_ incubator until surgical reimplantation into the oviducts of pseudopregnant CD1 surrogate females (Charles River Laboratories; 20-30 embryos per female) ^32–34^. The number of embryos electroporated, transferred, and resulting live-born pups are summarized in **Fig. S2**.

### Genomic DNA Preparation and PCR Genotyping

Founders and pups from germline transmission (GLT) breeding were identified by toe clipping, which was done in compliance with IACUC-approved protocols (IACUC-2018-00419). Genomic DNA was extracted according to previous methods. Briefly, each toe biopsy was digested in a 1.5 mL Eppendorf tube containing 100 μL of alkaline lysis buffer (25 mM NaOH, 0.2 mM EDTA) and incubated at 95°C for 20 minutes under shaking. After incubation, 100 μL of neutralization buffer (40 mM Tris-HCl) was added and mixed. The neutralized lysate was used as the PCR template directly or stored at −20 °C.

For genotyping most mouse strains, four primers were chosen: two outer primers flanking the edited region (WT-F and WT-R) and two mutation-specific primers (Mut-F and Mut-R)^35^. The outer WT primers were located at least 50bp from homology arm end, depending on sequence context. The inner mutation-specific primers were designed adjacent to the mutation site, with the 3′ end of each primer precisely aligned to the mutation for allele-specific amplification. **Fig. S3** lists all primer sequences and expected PCR product sizes. Primers were selected using Primer3Plus^36^. All PCR primers were designed with the same annealing temperature (approximately 58°C) to make PCR procedures standardize. PCR was performed using 2× GoTaq® G2 Master Mixes (Promega) with gene-specific primers sets (0.3 mM of each primer). To maximize specificity, we used touchdown PCR protocol: initial denaturation at 95°C for 5 min; 10 touchdown cycles of 94°C for 30 s, 63°C for 30 s (decreasing −0.5°C per cycle), and 68°C for 45 s; followed by 28 standard cycles of 94°C for 30 s, 58°C for 30 s, and 72°C for 45 s; with a final extension at 72°C for 7 min. The PCR product was analyzed on a 1.2 to 2% agarose gel, depending on the amplicon size.

All samples were first screened by allele-specific PCR using WT-F/Mut-R and Mut-F/WT-R primer pairs to detect the presence of the designed mutation. Samples positive for both allele-specific PCR products were selected as candidates. The target region was amplified using the WT-F/WT-R primer pair, and PCR products of the expected size were purified using the Zymoclean Gel DNA Recovery Kit (Zymo Research) following to the manufacturer’s protocol. Sanger sequencing of the Purified DNA was conducted at Genewiz (Azenta Life Sciences). Raw Sanger chromatograms were analyzed using our in-house TraceAllele portal, which was developed based on the analytical principles used by

DECODR and ICE^37,38^ for mixed trace decomposition. The target sequence, WT reference, and candidate indels were evaluated within a 25bp to 100bp window surrounding the Cas9 cleavage site. TraceAllele estimates were used together with manual chromatogram inspection and subsequent sequence confirmation. Details for all CRISPR mouse allele generations, genotype and Sanger sequencing confirmation are compiled in **Figs. S4-S17**.

### Mouse Sperm Cryopreservation and IVF-Based Quality Control

Sperm cryopreservation was conducted on G1 males with confirmed germline transmission who had showed fertility by successfully mating naturally with WT females^39^. Sperm cryopreservation and IVF were carried out in accordance with CARD method^40^. Briefly, each GLT G1 male was euthanized by cervical dislocation, and both cauda epididymides were collected and cleaned of adipose tissue. Sperm was obtained by deep incisions in the epididymides and resuspended in CARD FERTIUP® Cryoprotectant (Cosmo Bio) at 37°C for 3 min. The sperm suspension was loaded into Sperm straws, heat-sealed, and cryopreserved by floating on the surface of liquid nitrogen for 10 min before full submersion for long-term storage.

For IVF-based QC, frozen straws were thawed at 37°C for 10 min and sperm was preincubated in FERTIUP® (PM) (Cosmo Bio) for 30 min at 37°C, 5% CO_2_ for capacitation. C57BL/6J female mice were superovulated by intraperitoneal injection of CARD HyperOva® (Cosmo Bio) followed by 10 IU hCG 48 h later. Cumulus-oocyte complexes (COCs) were collected 15-17 h after hCG injection and co-incubated with preincubated sperm for 3 h using the CARD Medium Kit (Cosmo Bio) according to the manufacturer’s protocol. Next morning, 2-cell embryos were counted, and the fertilization rate was calculated as the number of two-cell embryos divided by the total number of oocytes used for IVF. 10-20 resulting 2-cell embryos were transferred into pseudopregnant CD1 surrogate females to produce G2 offspring. G2 pups were genotyped as described above to confirm germline transmission of the designed mutation.

### Protein Modeling

Computational modeling was performed as an exploratory, variant-class-specific analysis of selected patient-associated alleles and their corresponding mouse orthologs. Four complementary approaches were used. For substitutions within structured domains experimentally determined structures or AlphaFold-based models were examined at the affected residue^41^. FoldX calculations were performed in five computational repeats to estimate changes in folding free energy (ΔΔG) where compatible with the modeled structure^7^; C1R was also examined with PyRosetta^8^. Positive ΔΔG values were interpreted as unfavorable to the modeled protein conformation, not as direct evidence of loss of biological activity. For collagen Gly-X-Y substitutions, sequence position, local triple-helical context, and published evidence were assessed; single-chain FoldX stability estimates were not treated as valid measures of the mutant collagen triple helix. For nonsense and frameshift alleles, edited transcript sequences, premature termination codon positions, predicted domain losses and the conventional exon-junction rule for nonsense-mediated mRNA decay (NMD^12^; approximately 50– 55 nucleotides upstream of the final exon–exon junction) were evaluated. Finally, the splice-acceptor and missense/splice-associated alleles were examined for predicted effects on exon 6 recognition, including hypothetical exon skipping and cryptic splice-site use. Human and mouse residues were annotated separately.

## Acknowledgements

The authors thank the past and present members of the Transgenic Mouse core facility at MUSC for their important contributions to this work as well as the Department of Regenerative Medicine and Cell Biology for administrative services. We are profoundly grateful to the individuals and families living with all subtypes of Ehlers–Danlos syndromes and hypermobility spectrum disorders. Their willingness to share their experiences, perspectives, and hopes has been essential in shaping this work and continues to guide the questions we ask and the directions we pursue. Their resilience, advocacy, and unwavering commitment to improving the future for others remain at the heart of our research and the driving force behind our mission. We also extend our sincere appreciation to Jon Rodis of the Connective Tissue Coalition for his steadfast leadership, advocacy, and dedication to this historically underserved community. Finally, we gratefully acknowledge Donna Sullivan, Founder and Executive Director of Elevate Rare, and the organization’s team of patient leaders, whose work is grounded in lived experience with a deep commitment to advancing understanding, visibility, and support for rare and understudied disease communities. Their collective efforts continue to inspire and help shape our expanding mission to better understand all subtypes of Ehlers–Danlos syndrome. The authors have reviewed and edited this manuscript and take full responsibility for the content of this publication.

## Data and resource availability

All relevant data and details of resources can be found within the article and its supplementary information. The corresponding author will make these mouse strain available to the research community upon request through https://www.thenorrislab.com/mice. Health-monitoring reports for all animal housing rooms used in this study are available upon request.

## Supplementary figure legends

**Figure S1.**
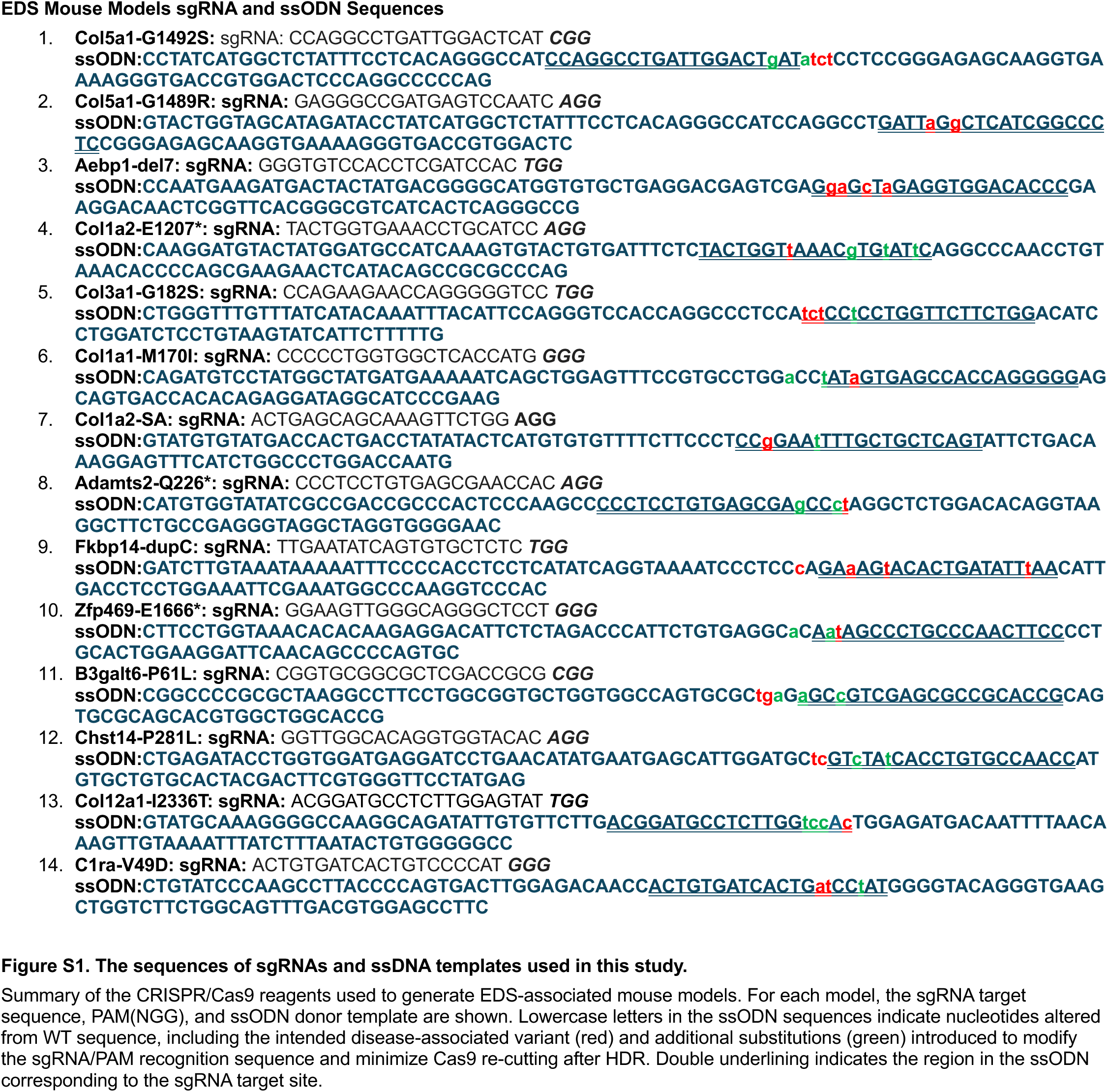
CRISPR/Cas9 genome-editing reagents used to generate patient-variant Ehlers–Danlos syndrome mouse models. Single-guide RNA (sgRNA) target sequences, protospacer adjacent motifs (PAMs; NGG) and single-stranded oligodeoxynucleotide (ssODN) donor templates are shown for each of the 14 targeted alleles. Lowercase letters within the donor templates indicate nucleotides altered from the wild-type sequence. Red lettering identifies intended disease-associated nucleotide alterations, whereas green lettering indicates additional substitutions introduced to modify sgRNA or PAM recognition and minimize Cas9-mediated re-cleavage following homology-directed repair (HDR). Double underlining identifies the region of the donor template corresponding to the sgRNA target sequence.

**Figure S2.**
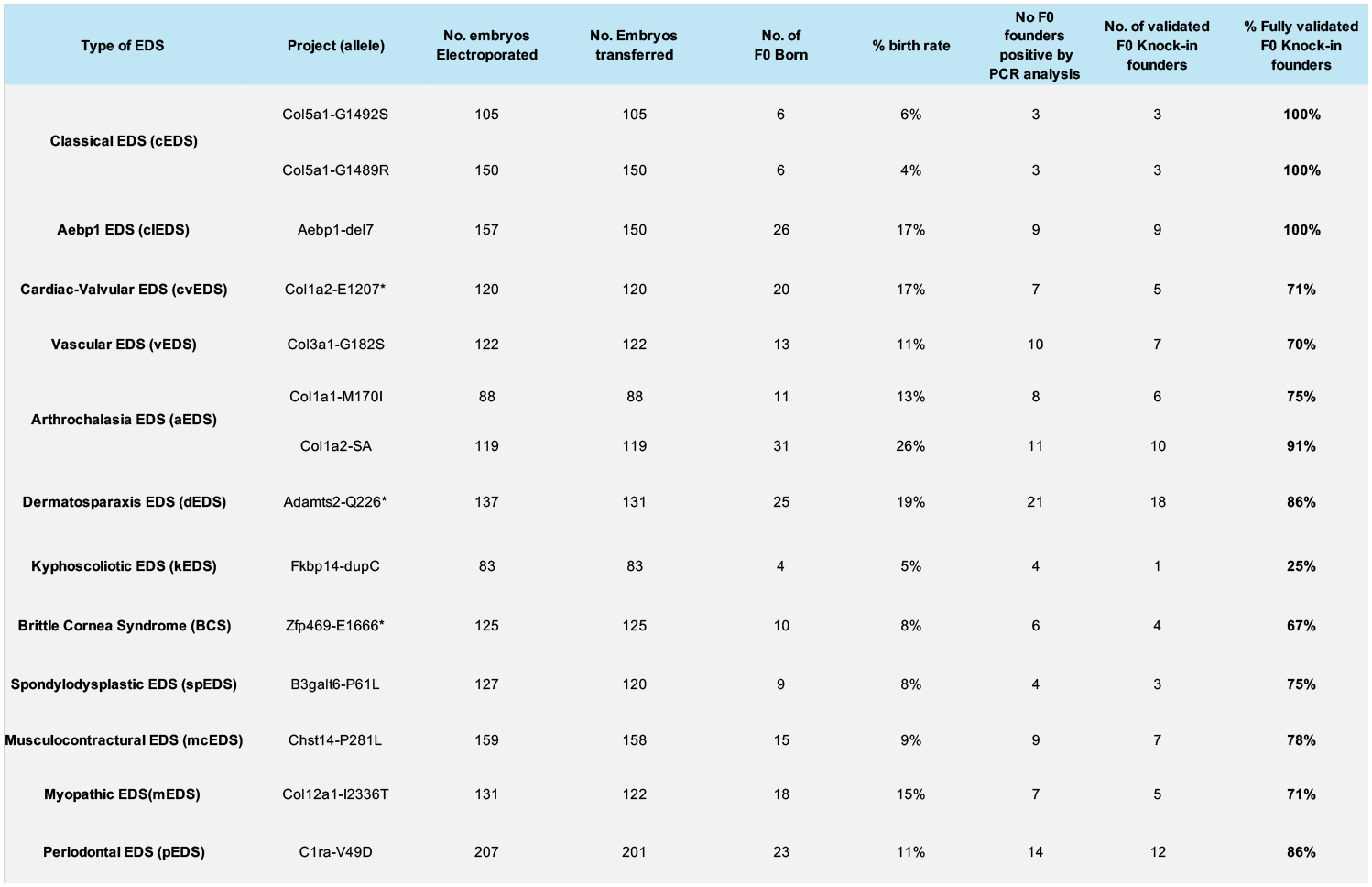
Genome-editing efficiency and founder validation across patient-variant Ehlers–Danlos syndrome mouse models. Summary of CRISPR/Cas9-mediated genome editing for 14 targeted alleles representing 12 genetically defined Ehlers–Danlos syndrome (EDS) subtypes. The table lists the number of embryos electroporated and transferred, live-born founder animals, birth rates, founders identified by initial polymerase chain reaction (PCR) screening and sequence-validated knock-in founders. Birth rates were calculated relative to the number of transferred embryos. Founder validation rates were calculated as the percentage of PCR-positive candidates confirmed by Sanger sequencing. F0, founder generation; SA, splice acceptor; *, premature termination codon.

**Figure S3.**
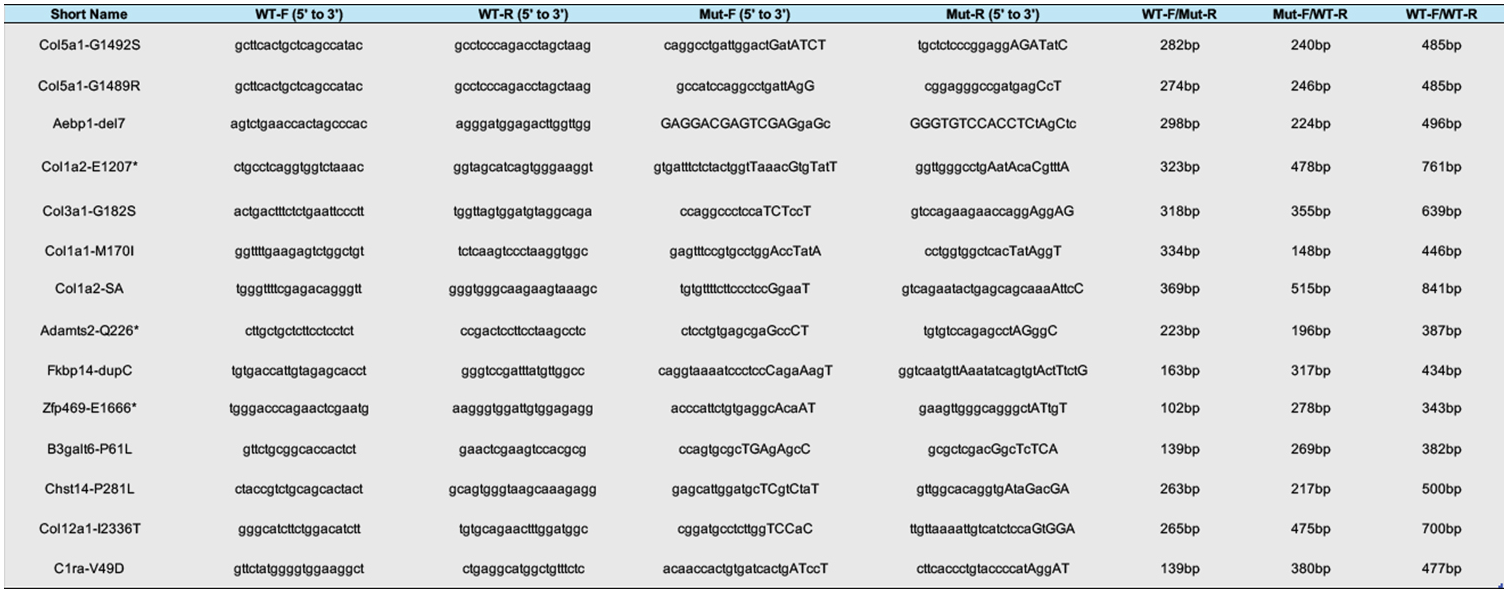
Allele-specific genotyping primers and expected amplification products for genetically engineered Ehlers–Danlos syndrome mouse lines. Forward and reverse primer sequences targeting wild-type flanking regions and engineered alleles are provided for each of the 14 targeted genetic alterations. Expected polymerase chain reaction (PCR) product sizes are indicated for the two allele-specific primer combinations (WT-F/Mut-R and Mut-F/WT-R) and the outer flanking primer combination (WT-F/WT-R), which was used to amplify the targeted genomic region for sequence validation. All primer sequences are presented in the 5′ to 3′ orientation. WT, wild type; Mut, mutant-specific; F, forward primer; R, reverse primer; bp, base pairs; SA, splice acceptor; *, premature termination codon.

**Figure S4.**
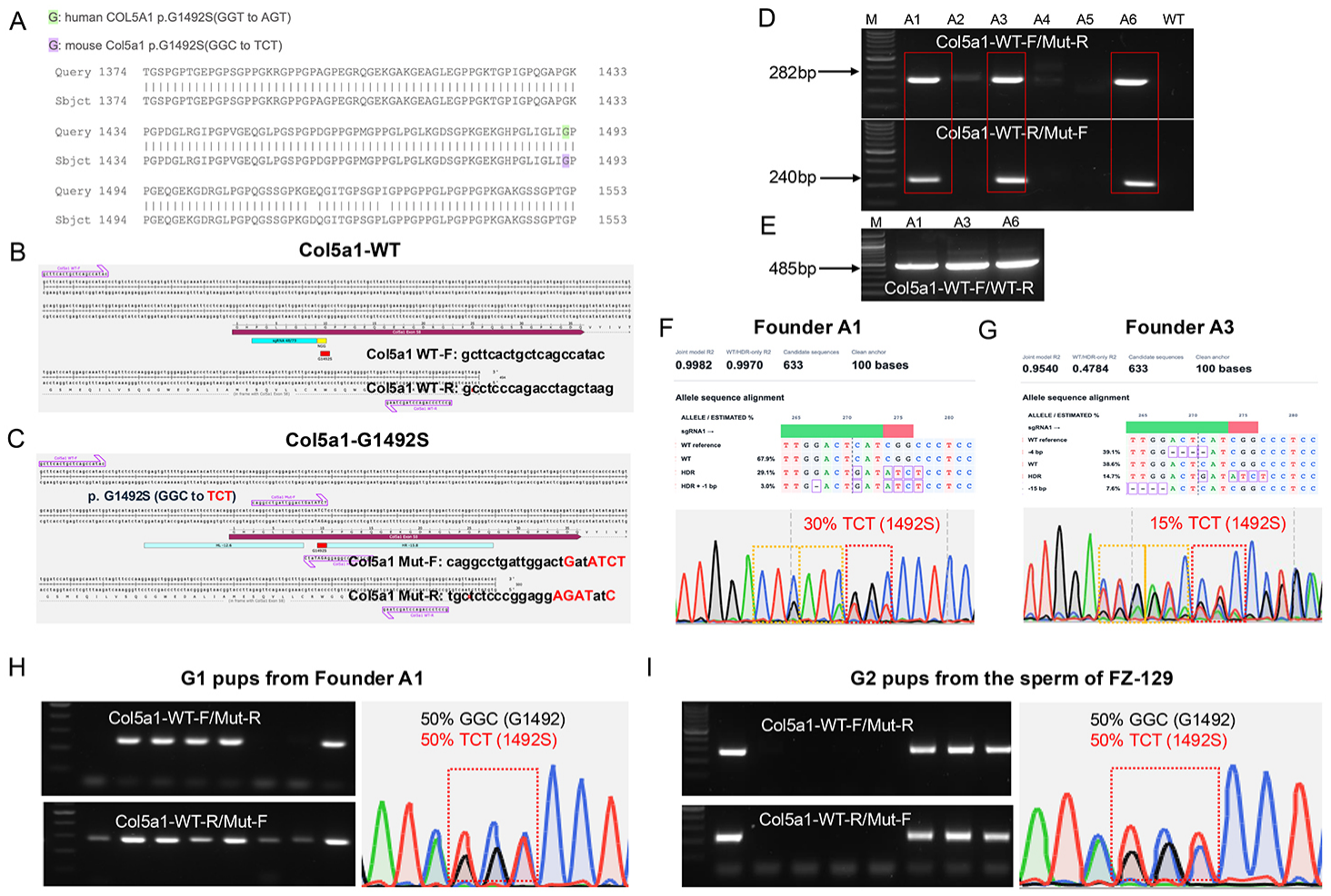
Generation, germline transmission and cryorecovery of the classical Ehlers–Danlos syndrome-associated *Col5a1* G1492S mouse line. (A) Human COL5A1 and mouse Col5a1 protein sequence alignment identifying the conserved glycine residue targeted for substitution with serine. (B,C) Wild-type and engineered genomic sequences showing the targeted nucleotide alterations and genotyping primer locations. (D) Allele-specific polymerase chain reaction (PCR) screening of founder animals using primer combinations generating expected products of 282 and 240 bp. (E) Amplification of the targeted genomic region using flanking primers, generating a 485-bp product for sequence validation. (F,G) Sanger sequencing chromatograms for founders A1 and A3 (H) Genotyping and sequence confirmation of germline transmission in G1 offspring derived from founder A1. (I) Confirmation of the engineered allele in G2 offspring recovered using cryopreserved sperm (FZ-129). WT, wild type; Mut, mutant-specific; M, DNA size marker; F, forward primer; R, reverse primer; HDR, homology-directed repair; bp, base pairs; G1 and G2, first and second generations, respectively.

**Figure S5.**
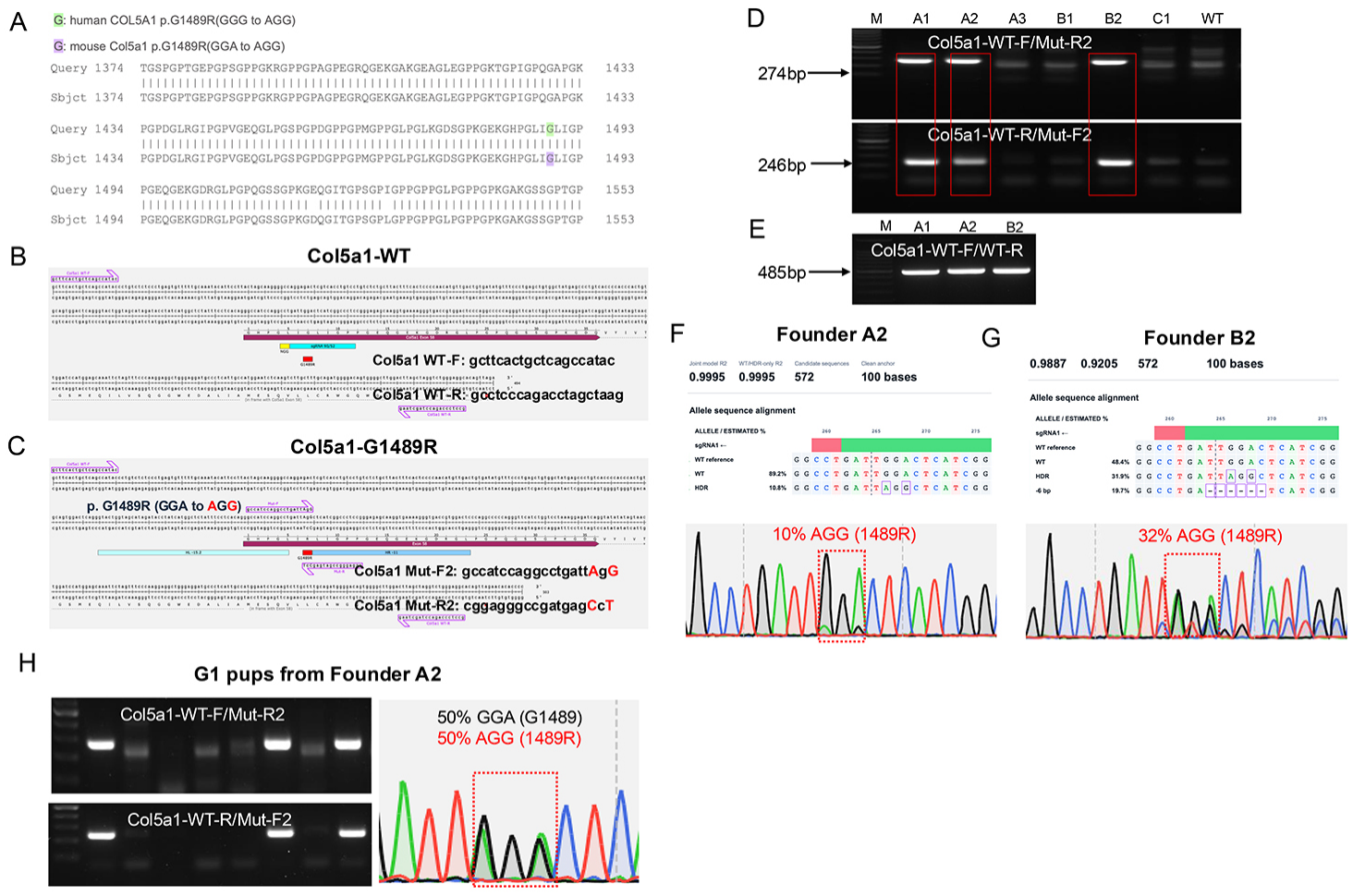
Generation and germline transmission of the classical Ehlers–Danlos syndrome-associated *Col5a1* G1489R mouse line. (A) Human COL5A1 and mouse Col5a1 protein sequence alignment showing conservation of the glycine residue targeted for substitution with arginine. (B,C) Wild-type and engineered genomic sequences illustrating the intended nucleotide alterations and genotyping primer locations. (D) Allele-specific polymerase chain reaction (PCR) screening of founders using expected amplification products of 274 and 246 bp. (E) Amplification of the targeted genomic region, generating a 485-bp product for sequence validation. (F,G) Sanger sequencing chromatograms of founders A2 and B2. (H) Genotyping and sequence confirmation of germline transmission in G1 offspring derived from founder A2. Although germline transmission was established, viable sperm could not be recovered for cryopreservation and subsequent rederivation of this line. WT, wild type; Mut, mutant-specific; M, DNA size marker; F, forward primer; R, reverse primer; HDR, homology-directed repair; bp, base pairs; G1, first generation.

**Figure S6.**
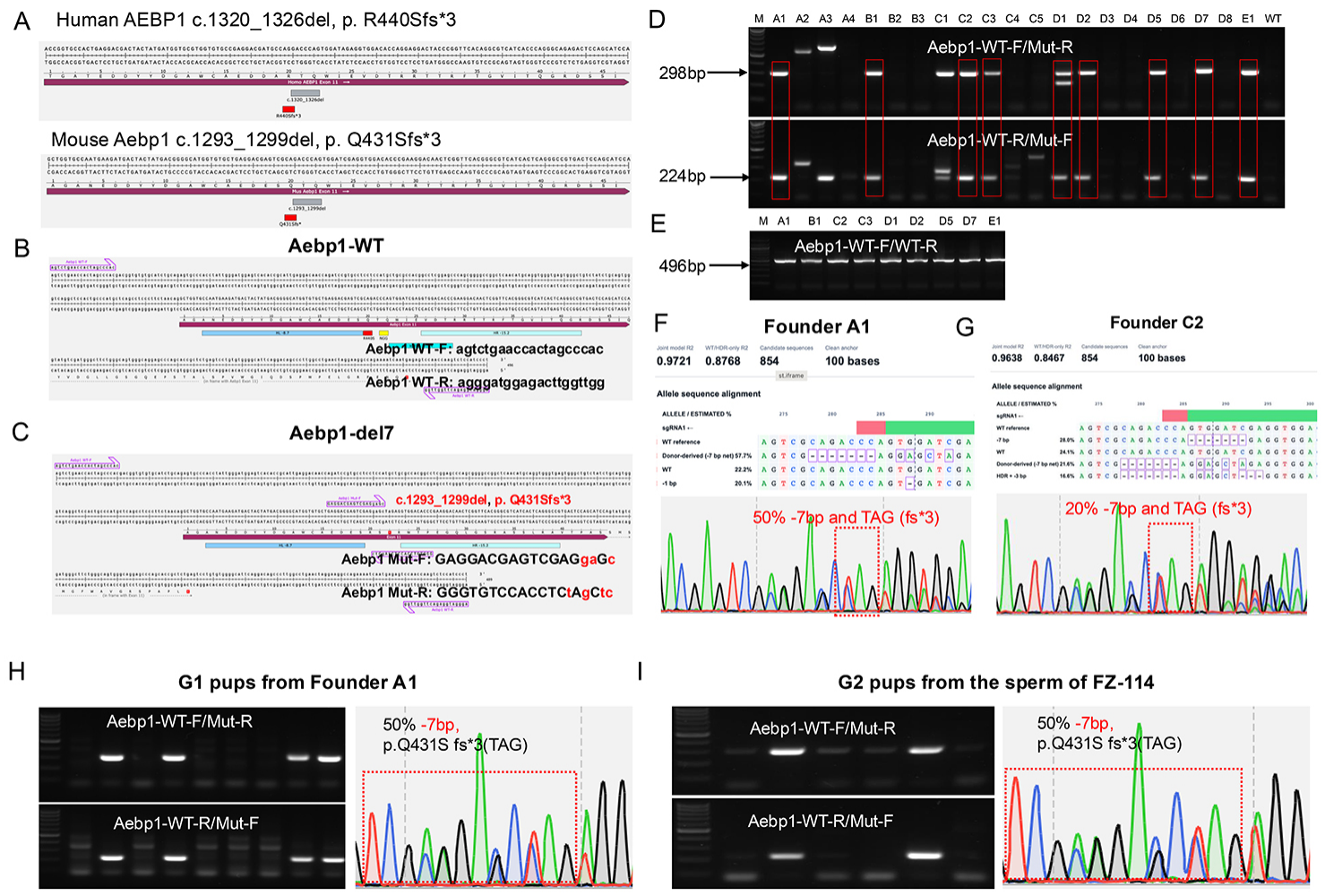
Generation, germline transmission and cryorecovery of the classical-like Ehlers–Danlos syndrome type 2-associated *Aebp1* deletion mouse line. (A) Human AEBP1 and orthologous mouse *Aebp1* genomic sequences showing the human c.1320_1326del (p.Arg440Serfs*3) variant and corresponding mouse c.1293_1299del (p.Gln431Serfs*3) alteration. (B,C) Wild-type and engineered mouse genomic sequences illustrating the seven-nucleotide deletion and genotyping primer locations. (D) Allele-specific polymerase chain reaction (PCR) screening of founders using expected products of 298 and 224 bp. (E) Amplification of the targeted genomic region using flanking primers, with a nominal product size of 496 bp. (F,G) Sanger sequencing chromatograms of founders A1 and C2. (H) Genotyping and sequence confirmation of germline transmission in G1 offspring derived from founder A1. (I) Confirmation of the engineered deletion in G2 offspring recovered using cryopreserved sperm (FZ-114). WT, wild type; Mut, mutant-specific; M, DNA size marker; F, forward primer; R, reverse primer; bp, base pairs; fs, frameshift; *, premature termination codon; G1 and G2, first and second generations, respectively.

**Figure S7.**
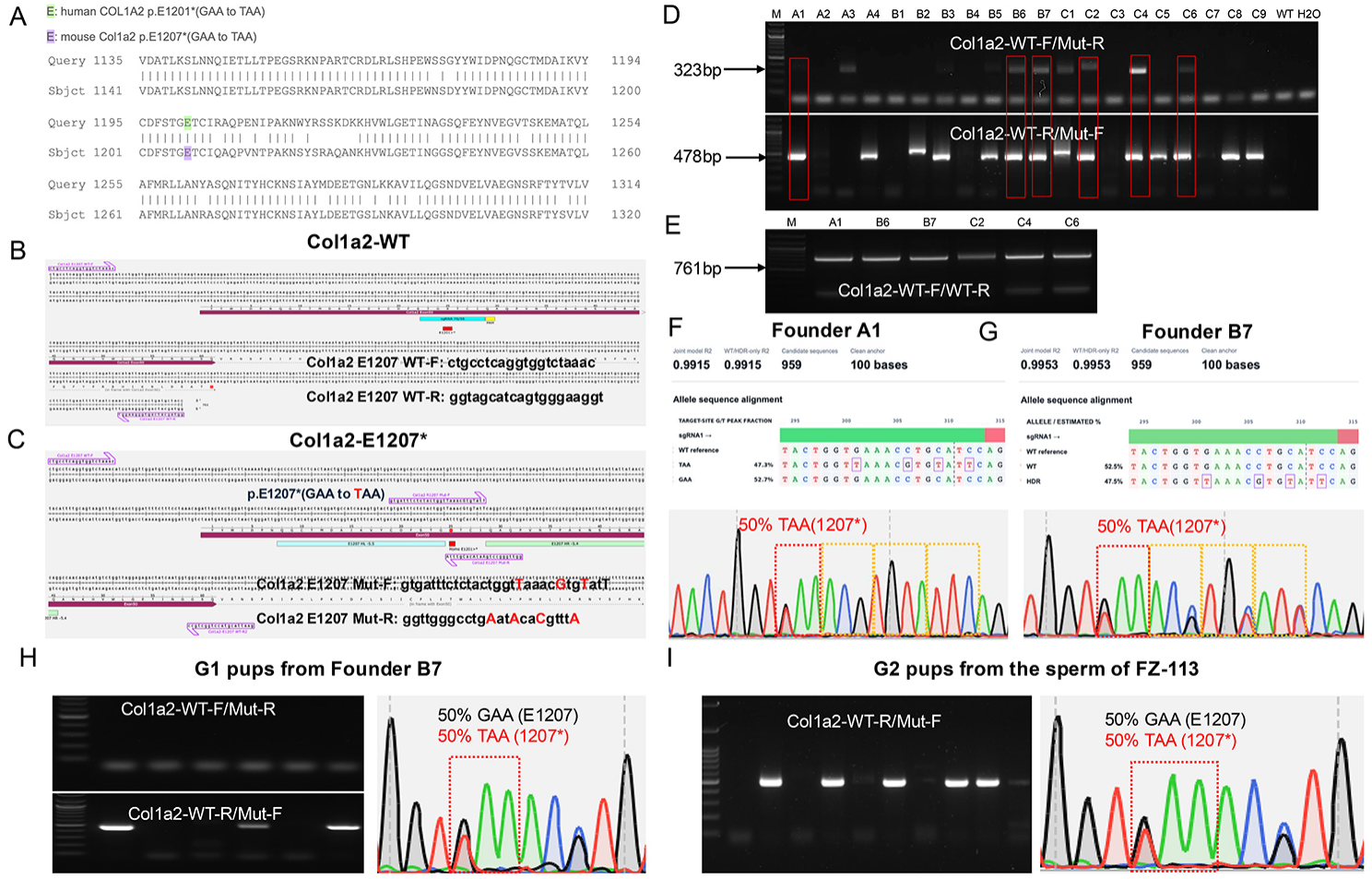
Generation, germline transmission and cryorecovery of the cardiac-valvular Ehlers–Danlos syndrome-associated Col1a2 E1207 mouse line. (A) Human COL1A2 and mouse Col1a2 protein sequence alignment identifying the orthologous glutamate residues corresponding to the human p.Glu1201* and mouse p.Glu1207* variants. (B,C) Wild-type and engineered genomic sequences showing introduction of the premature termination codon and genotyping primer locations. (D) Allele-specific polymerase chain reaction (PCR) screening of founders using expected products of 323 and 478 bp. (E) Amplification of the targeted genomic region, generating a 761-bp product for sequence validation. (F,G) Sanger sequencing chromatograms of founders A1 and B7. (H) Genotyping and sequence confirmation of germline transmission in G1 offspring derived from founder B7. (I) Confirmation of the engineered allele in G2 offspring recovered using cryopreserved sperm (FZ-113). WT, wild type; Mut, mutant-specific; M, DNA size marker; F, forward primer; R, reverse primer; HDR, homology-directed repair; bp, base pairs; *, premature termination codon; G1 and G2, first and second generations, respectively.

**Figure S8.**
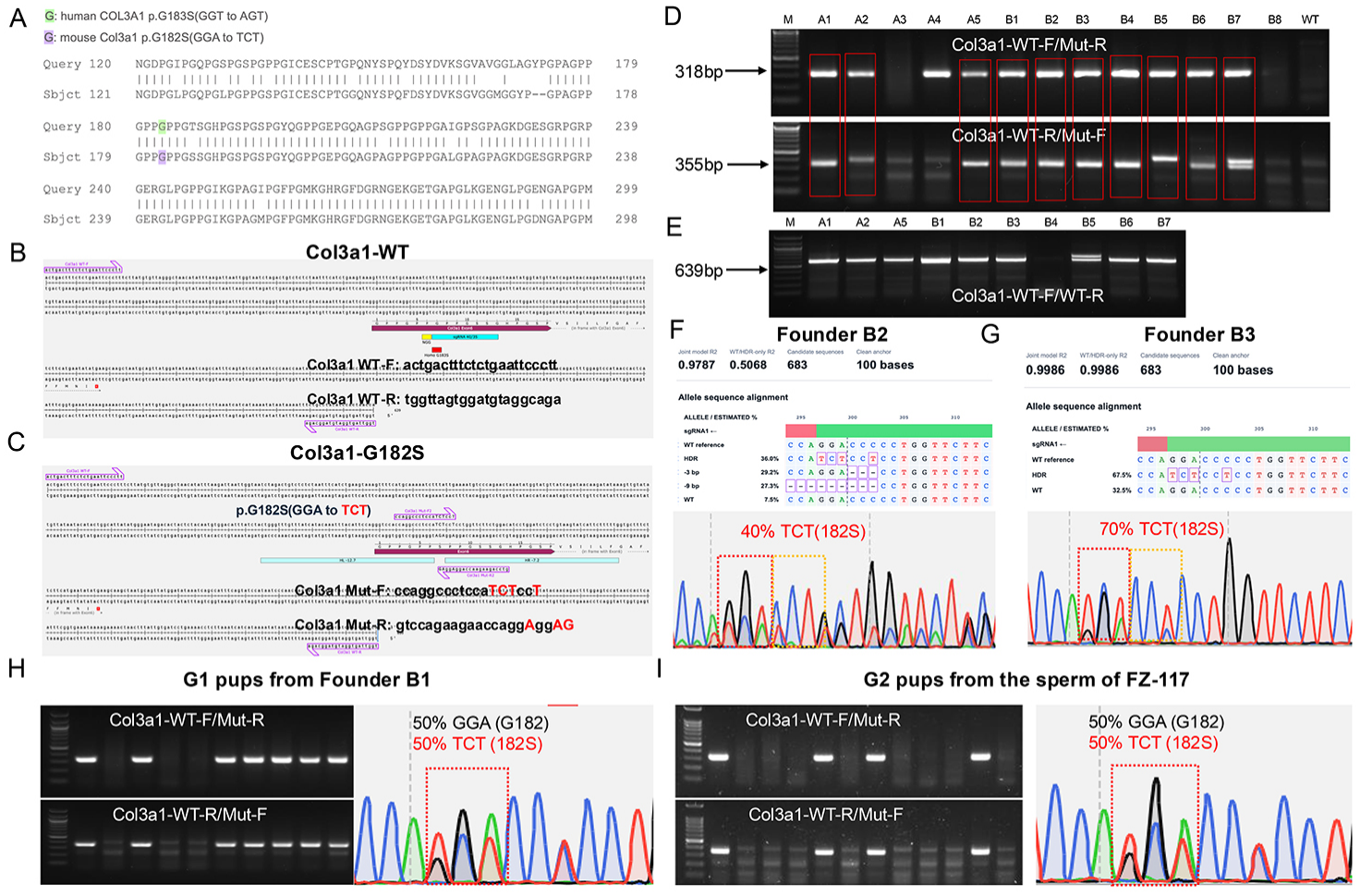
Generation, germline transmission and cryorecovery of the vascular Ehlers–Danlos syndrome-associated *Col3a1* G182S mouse line. (A) Human COL3A1 and mouse Col3a1 protein sequence alignment identifying the orthologous glycine residues corresponding to the human p.Gly183Ser and mouse p.Gly182Ser variants. (B,C) Wild-type and engineered genomic sequences showing the intended glycine-to-serine substitution and genotyping primer locations. (D) Allele-specific polymerase chain reaction (PCR) screening of founders using expected products of 318 and 355 bp. (E) Amplification of the targeted genomic region, generating a 639-bp product for sequence validation. (F,G) Sanger sequencing chromatograms of founders B2 and B3. (H) Genotyping and sequence confirmation of germline transmission in G1 offspring derived from founder B1. (I) Confirmation of the engineered allele in G2 offspring recovered using cryopreserved sperm (FZ-117). WT, wild type; Mut, mutant-specific; M, DNA size marker; F, forward primer; R, reverse primer; HDR, homology-directed repair; bp, base pairs; G1 and G2, first and second generations, respectively.

**Figure S9.**
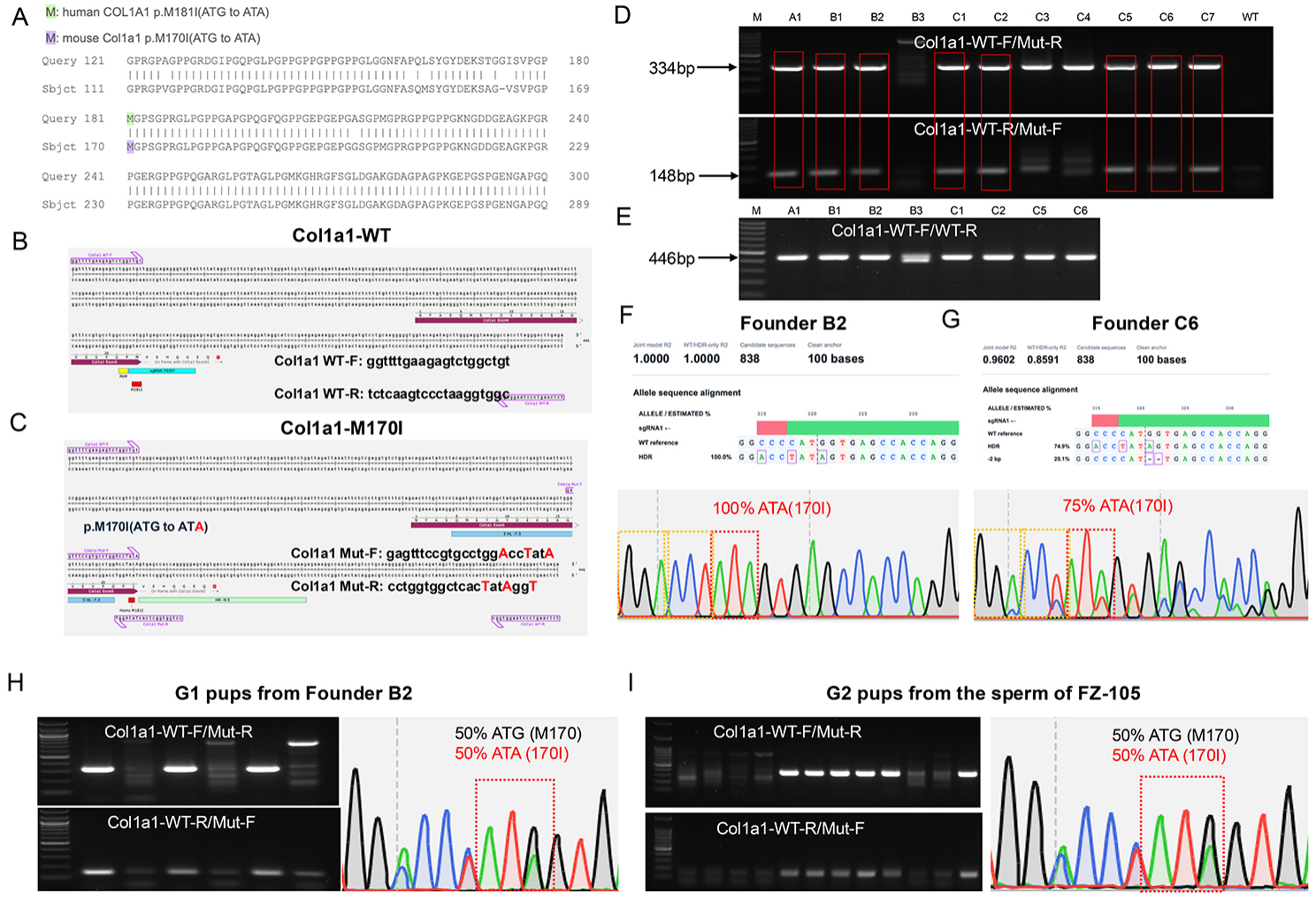
Generation, germline transmission and cryorecovery of the arthrochalasia Ehlers–Danlos syndrome-associated *Col1a1* M170I mouse line. (A) Human COL1A1 and mouse Col1a1 protein sequence alignment identifying the orthologous methionine residues corresponding to the human p.Met181Ile and mouse p.Met170Ile variants. (B,C) Wild-type and engineered genomic sequences showing the intended nucleotide substitution at the exon boundary and genotyping primer locations. (D) Allele-specific polymerase chain reaction (PCR) screening of founders using expected products of 334 and 148 bp. (E) Amplification of the targeted genomic region, generating a 446-bp product for sequence validation. (F,G) Sanger sequencing chromatograms of founders B2 and C6. (H) Genotyping and sequence confirmation of germline transmission in G1 offspring derived from founder B2. (I) Confirmation of the engineered allele in G2 offspring recovered using cryopreserved sperm (FZ-105). WT, wild type; Mut, mutant-specific; M, DNA size marker; F, forward primer; R, reverse primer; HDR, homology-directed repair; bp, base pairs; G1 and G2, first and second generations, respectively.

**Figure S10.**
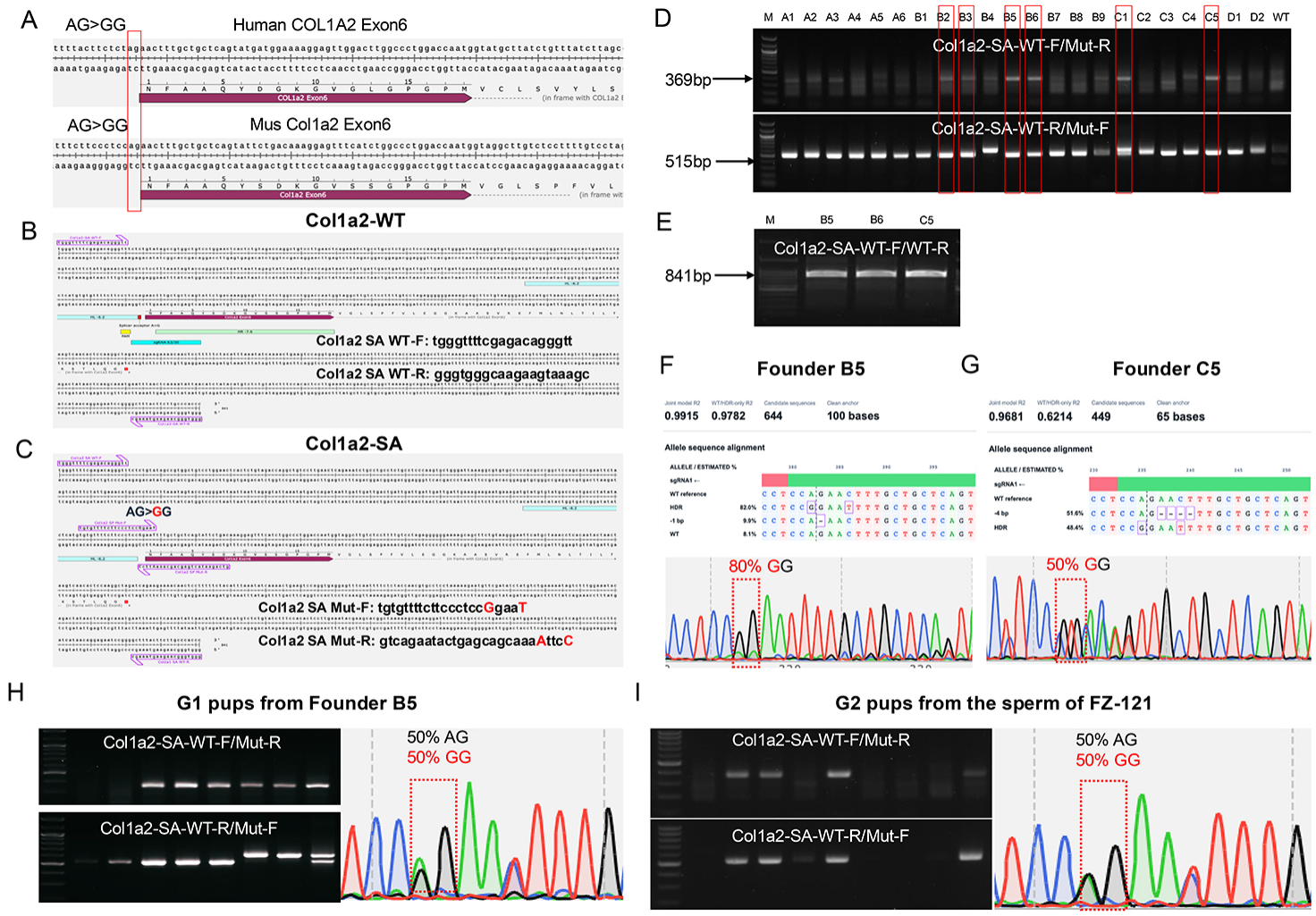
Generation, germline transmission and cryorecovery of the arthrochalasia Ehlers–Danlos syndrome-associated *Col1a2* splice-acceptor mouse line. (A) Human COL1A2 and mouse *Col1a2* genomic sequences illustrating conservation of the canonical splice-acceptor dinucleotide preceding exon 6 and the targeted AG-to-GG substitution. (B,C) Wild-type and engineered genomic sequences showing the altered splice-acceptor site and genotyping primer locations. (D) Allele-specific polymerase chain reaction (PCR) screening of founders using expected products of 369 and 515 bp. (E) Amplification of the targeted genomic region, generating an 841-bp product for sequence validation. (F,G) Sanger sequencing chromatograms of founders B5 and C5. (H) Genotyping and sequence confirmation of germline transmission in G1 offspring derived from founder B5. (I) Confirmation of the engineered splice-acceptor variant in G2 offspring recovered using cryopreserved sperm (FZ-121). WT, wild type; Mut, mutant-specific; M, DNA size marker; F, forward primer; R, reverse primer; HDR, homology-directed repair; SA, splice acceptor; bp, base pairs; G1 and G2, first and second generations, respectively.

**Figure S11.**
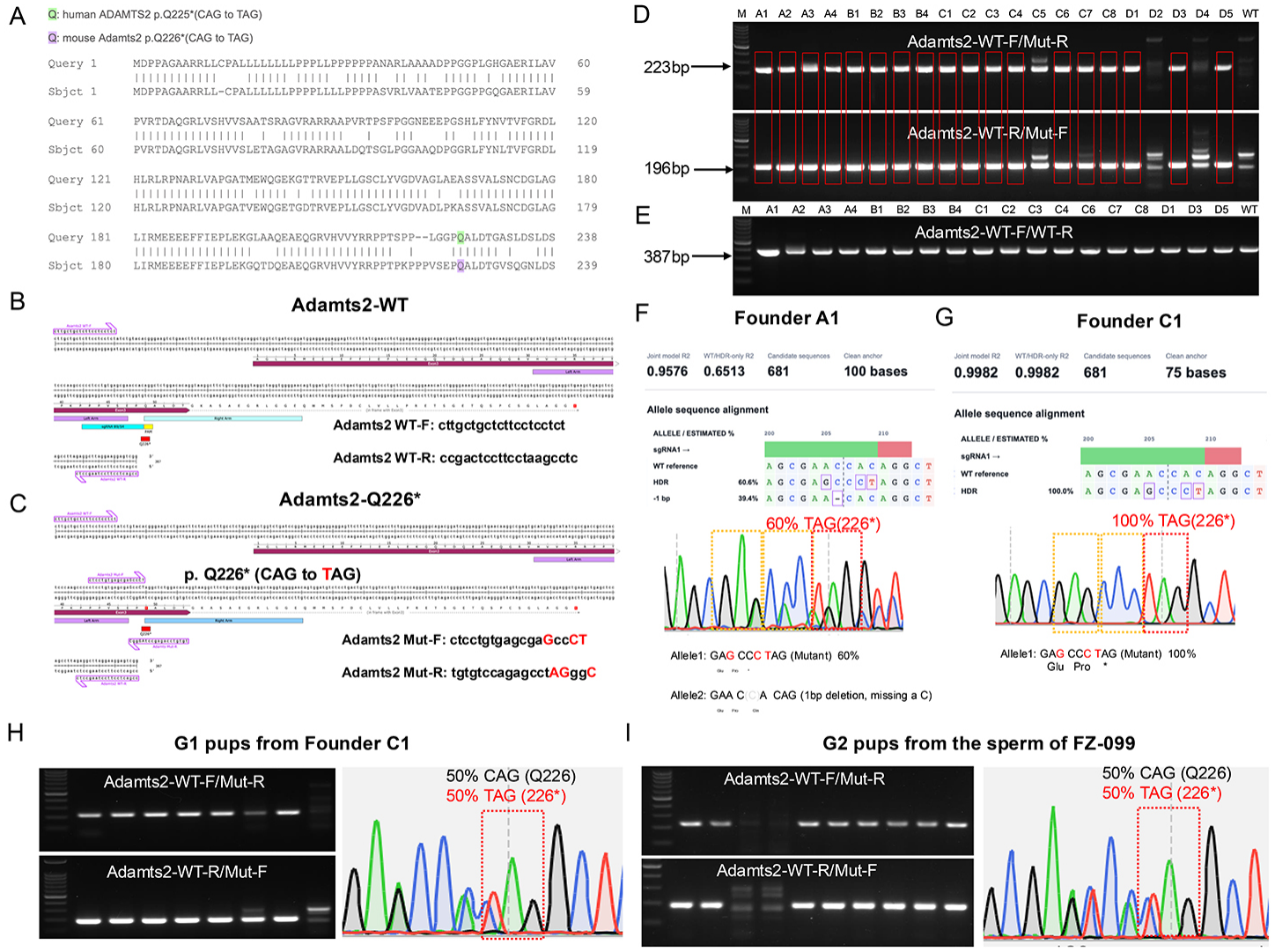
Generation, germline transmission and cryorecovery of the dermatosparaxis Ehlers–Danlos syndrome-associated Adamts2 Q226 mouse line. (A) Human ADAMTS2 and mouse Adamts2 protein sequence alignment identifying the orthologous glutamine residues corresponding to the human p.Gln225* and mouse p.Gln226* variants. (B,C) Wild-type and engineered genomic sequences showing introduction of the premature termination codon and genotyping primer locations. (D) Allele-specific polymerase chain reaction (PCR) screening of founders using expected products of 223 and 196 bp. (E) Amplification of the targeted genomic region, generating a 387-bp product for sequence validation. (F,G) Sanger sequencing chromatograms of founders A1 and C1. Founder A1 additionally contained a one-base-pair deletion. (H) Genotyping and sequence confirmation of germline transmission in G1 offspring derived from founder C1. (I) Confirmation of the engineered allele in G2 offspring recovered using cryopreserved sperm (FZ-099). WT, wild type; Mut, mutant-specific; M, DNA size marker; F, forward primer; R, reverse primer; HDR, homology-directed repair; bp, base pairs; *, premature termination codon; G1 and G2, first and second generations, respectively.

**Figure S12.**
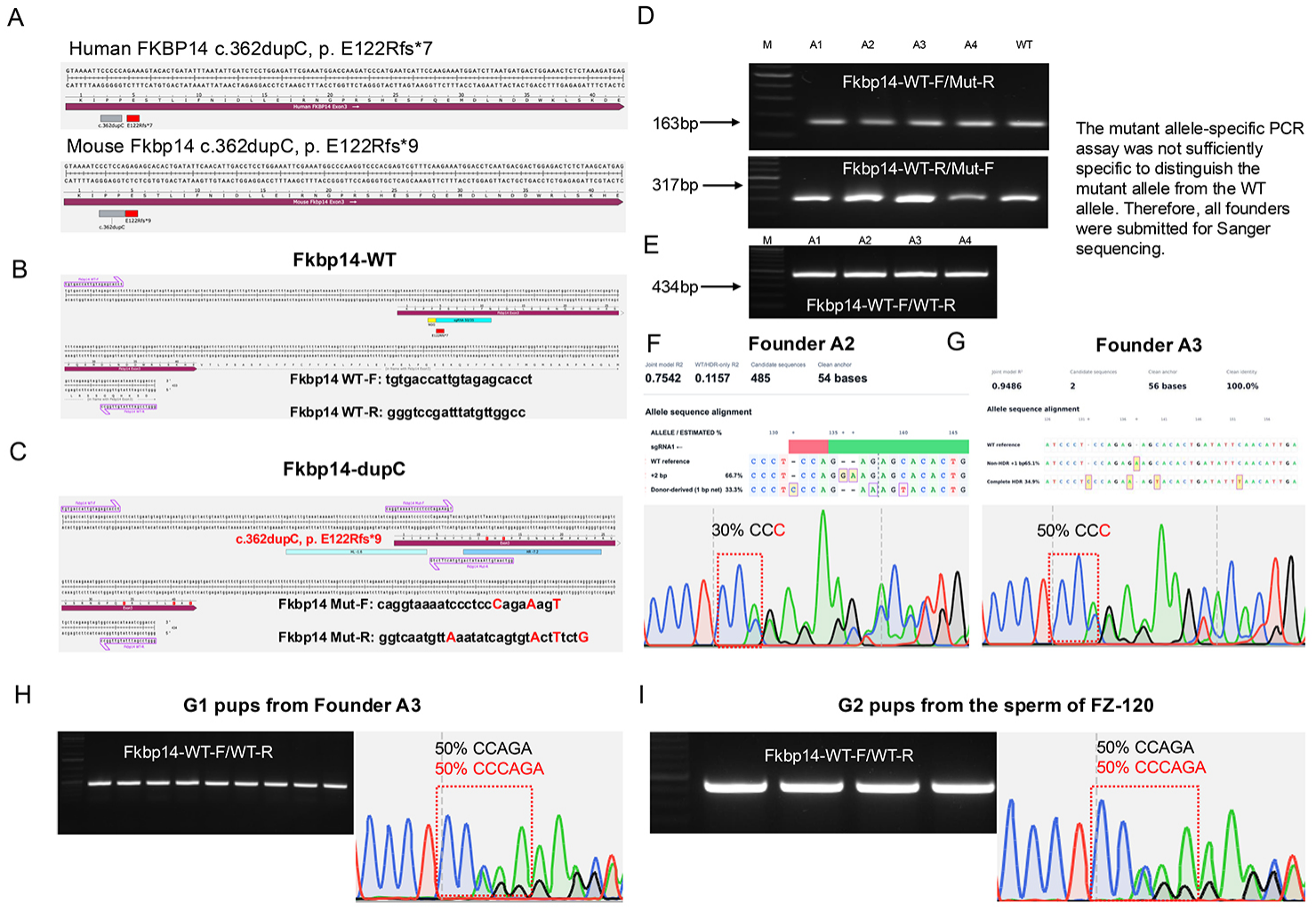
Generation, germline transmission and cryorecovery of the kyphoscoliotic Ehlers– Danlos syndrome-associated *Fkbp14* duplication mouse line. (A) Human FKBP14 and mouse *Fkbp14* genomic sequences illustrating the human c.362dupC (p.Glu122Argfs*7) variant and corresponding mouse c.362dupC (p.Glu122Argfs*9) alteration. (B,C) Wild-type and engineered genomic sequences showing the targeted cytosine duplication and genotyping primer locations. (D) Allele-specific polymerase chain reaction (PCR) screening using expected products of 163 and 317 bp. Because the allele-specific assay did not reliably discriminate between wild-type and mutant alleles, all founders were subjected to Sanger sequencing. (E) Amplification of the targeted genomic region, generating a nominal 434-bp product for sequence validation. (F,G) Sanger sequencing chromatograms of founders A2 and A3. (H) Genotyping and sequence confirmation of germline transmission in G1 offspring derived from founder A3. (I) Confirmation of the engineered duplication in G2 offspring recovered using cryopreserved sperm (FZ-120). WT, wild type; Mut, mutant-specific; M, DNA size marker; F, forward primer; R, reverse primer; HDR, homology-directed repair; bp, base pairs; fs, frameshift; *, premature termination codon; G1 and G2, first and second generations, respectively.

**Figure S13.**
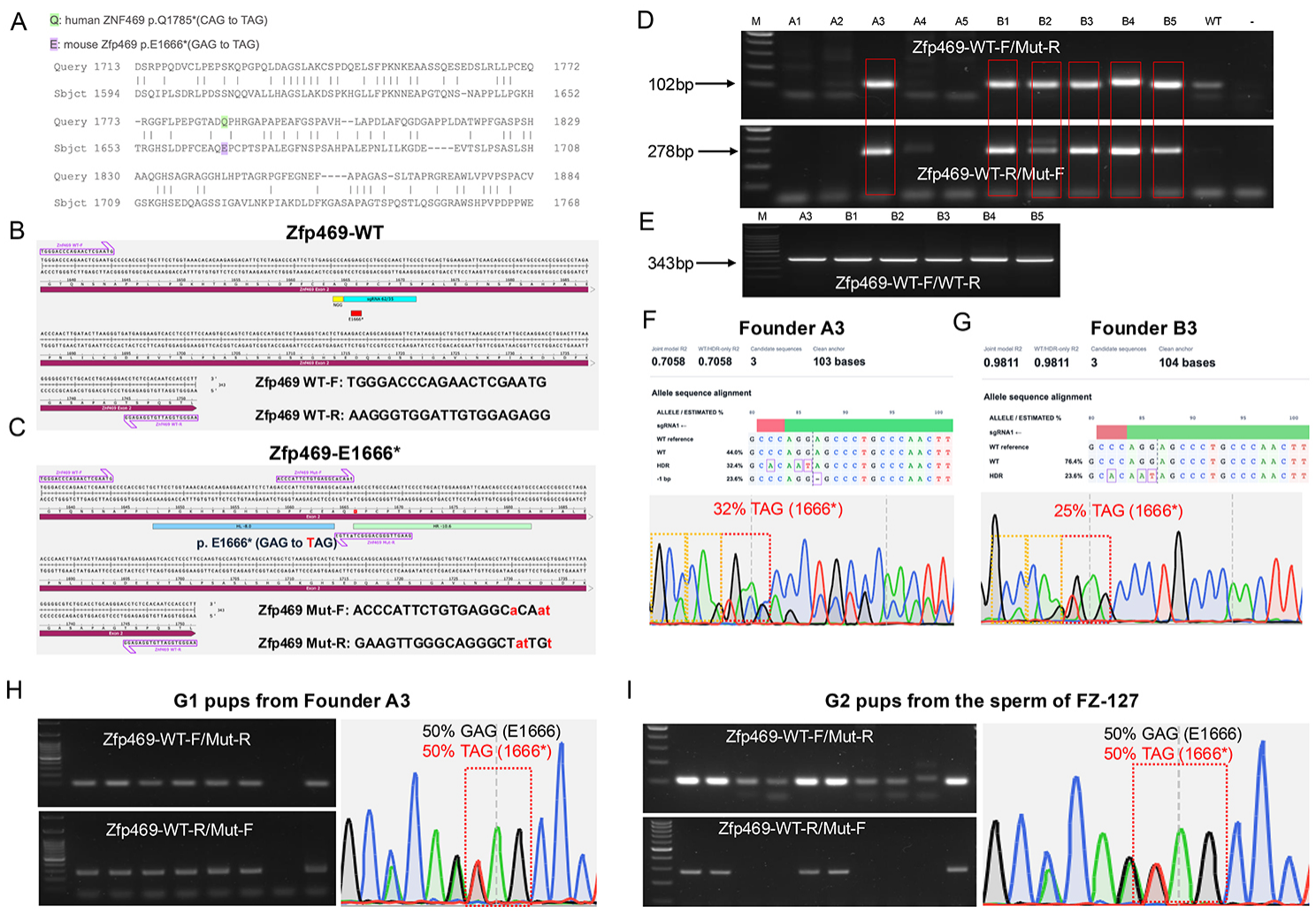
Generation, germline transmission and cryorecovery of the brittle cornea syndrome-associated Zfp469 E1666 mouse line. (A) Human ZNF469 and mouse Zfp469 protein sequence alignment identifying the orthologous positions corresponding to the human p.Gln1785* and mouse p.Glu1666* variants. (B,C) Wild-type and engineered genomic sequences showing introduction of the premature termination codon and genotyping primer locations. (D) Allele-specific polymerase chain reaction (PCR) screening of founders using expected products of 102 and 278 bp. (E) Amplification of the targeted genomic region, generating a 343-bp product for sequence validation. (F,G) Sanger sequencing chromatograms of founders A3 and B3. (H) Genotyping and sequence confirmation of germline transmission in G1 offspring derived from founder A3. (I) Confirmation of the engineered allele in G2 offspring recovered using cryopreserved sperm (FZ-127). WT, wild type; Mut, mutant-specific; M, DNA size marker; F, forward primer; R, reverse primer; HDR, homology-directed repair; bp, base pairs; *, premature termination codon; G1 and G2, first and second generations, respectively.

**Figure S14.**
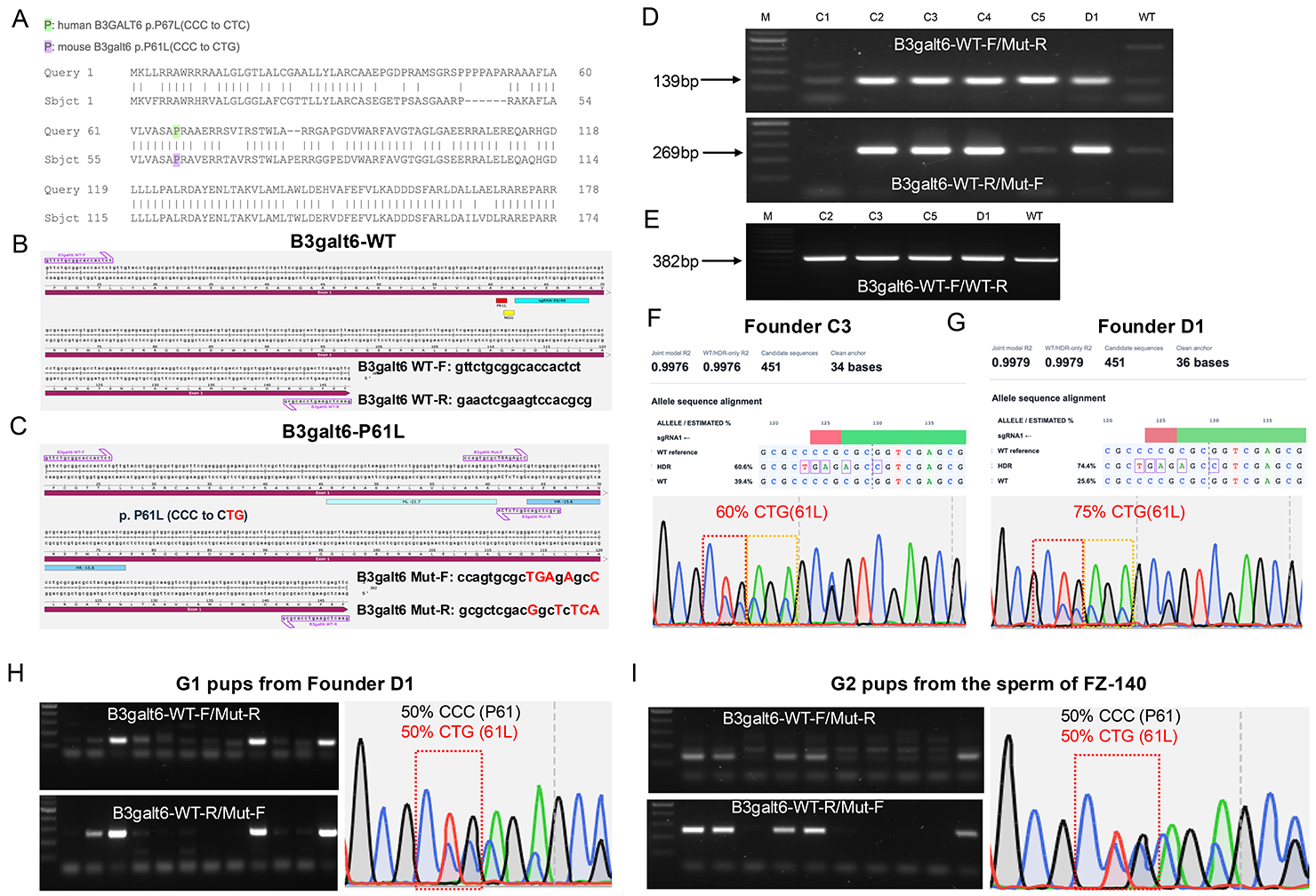
Generation, germline transmission and cryorecovery of the spondylodysplastic Ehlers–Danlos syndrome-associated *B3galt6* P61L mouse line. (A) Human B3GALT6 and mouse B3galt6 protein sequence alignment identifying the orthologous proline residues corresponding to the human p.Pro67Leu and mouse p.Pro61Leu variants. (B,C) Wild-type and engineered genomic sequences showing the intended proline-to-leucine substitution and genotyping primer locations. (D) Allele-specific polymerase chain reaction (PCR) screening of founders using expected products of 139 and 269 bp. (E) Amplification of the targeted genomic region, generating a 382-bp product for sequence validation. (F,G) Sanger sequencing chromatograms of founders C3 and D1. (H) Genotyping and sequence confirmation of germline transmission in G1 offspring derived from founder D1. (I) Confirmation of the engineered allele in G2 offspring recovered using cryopreserved sperm (FZ-140). WT, wild type; Mut, mutant-specific; M, DNA size marker; F, forward primer; R, reverse primer; HDR, homology-directed repair; bp, base pairs; G1 and G2, first and second generations, respectively.

**Figure S15.**
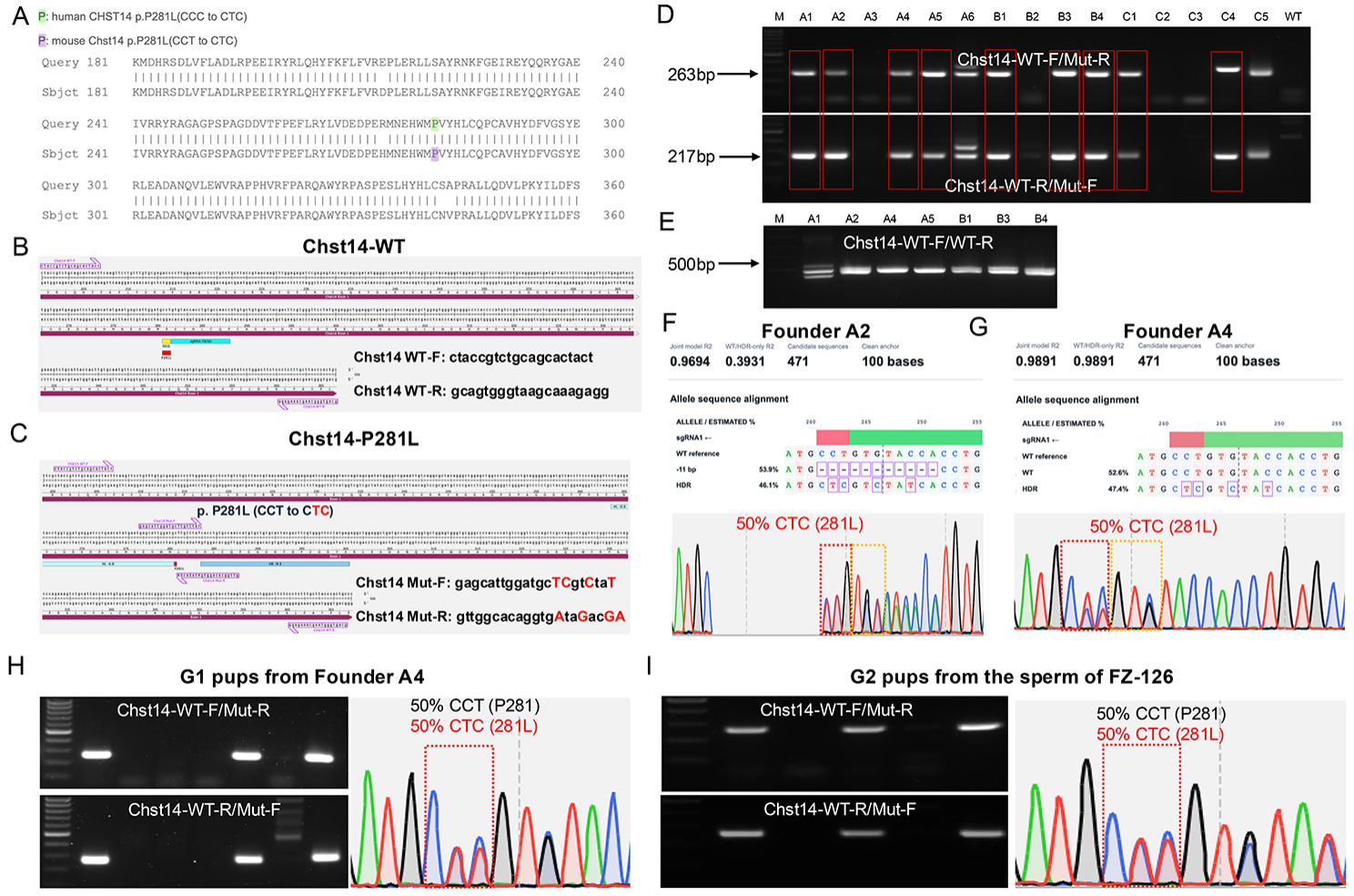
Generation, germline transmission and cryorecovery of the musculocontractural Ehlers–Danlos syndrome-associated *Chst14* P281L mouse line. (A) Human CHST14 and mouse Chst14 protein sequence alignment identifying the conserved proline residue targeted for substitution with leucine. (B,C) Wild-type and engineered genomic sequences showing the intended nucleotide alterations and genotyping primer locations. (D) Allele-specific polymerase chain reaction (PCR) screening of founders using expected products of 263 and 217 bp. (E) Amplification of the targeted genomic region, generating a 500-bp product for sequence validation. (F,G) Sanger sequencing chromatograms of founders A2 and A4. Founder A2 additionally contained an 11-bp deletion. (H) Genotyping and sequence confirmation of germline transmission in G1 offspring derived from founder A4. (I) Confirmation of the engineered allele in G2 offspring recovered using cryopreserved sperm (FZ-126). WT, wild type; Mut, mutant-specific; M, DNA size marker; F, forward primer; R, reverse primer; HDR, homology-directed repair; bp, base pairs; G1 and G2, first and second generations, respectively.

**Figure S16.**
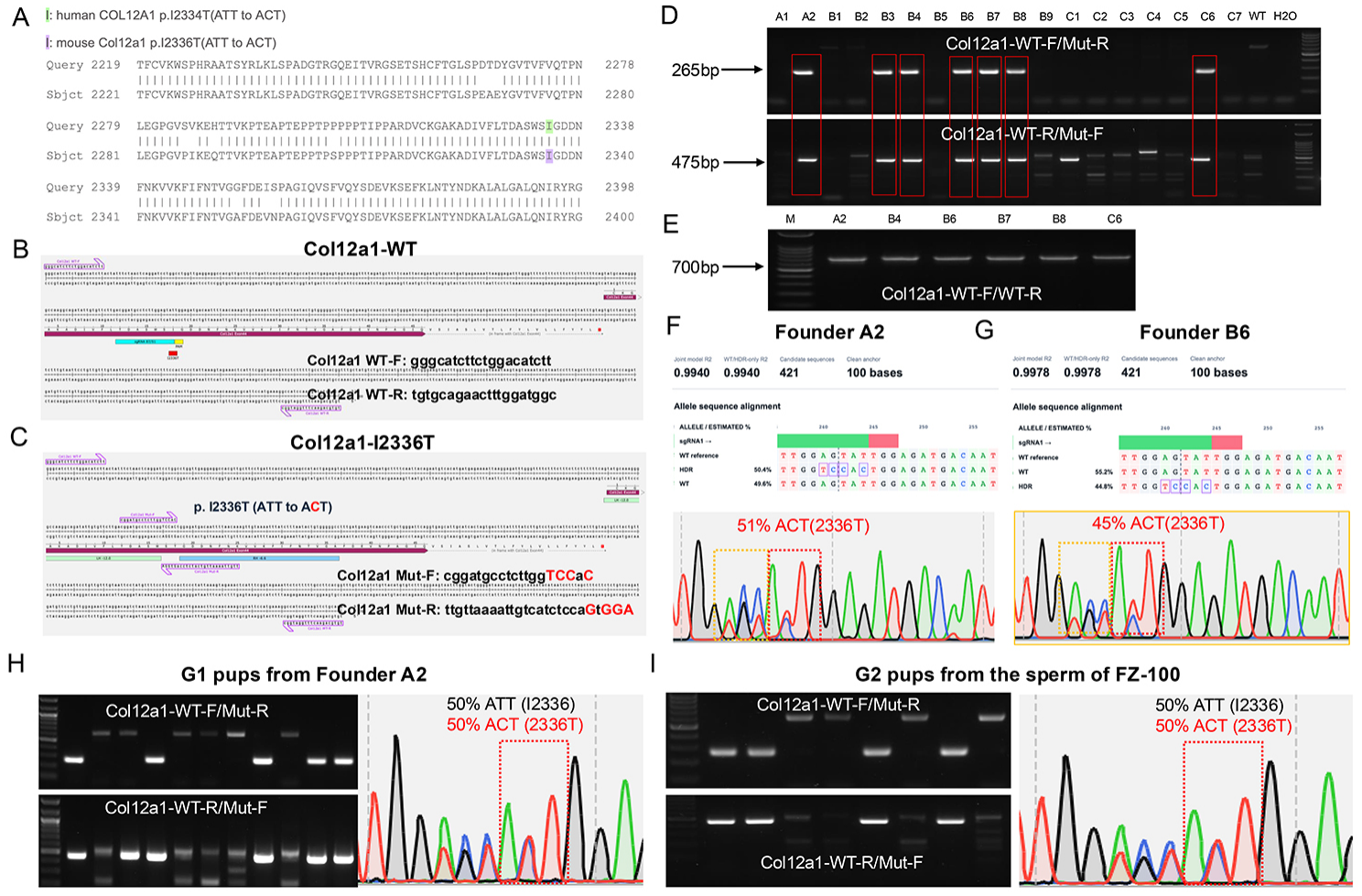
Generation, germline transmission and cryorecovery of the myopathic Ehlers–Danlos syndrome-associated *Col12a1* I2336T mouse line. (A) Human COL12A1 and mouse Col12a1 protein sequence alignment identifying the orthologous isoleucine residues corresponding to the human p.Ile2334Thr and mouse p.Ile2336Thr variants. (B,C) Wild-type and engineered genomic sequences showing the intended isoleucine-to-threonine substitution and genotyping primer locations. (D) Allele-specific polymerase chain reaction (PCR) screening of founders using expected products of 265 and 475 bp. (E) Amplification of the targeted genomic region, generating a 700-bp product for sequence validation. (F,G) Sanger sequencing chromatograms of founders A2 and B6. (H) Genotyping and sequence confirmation of germline transmission in G1 offspring derived from founder A2. (I) Confirmation of the engineered allele in G2 offspring recovered using cryopreserved sperm (FZ-100). WT, wild type; Mut, mutant-specific; M, DNA size marker; F, forward primer; R, reverse primer; HDR, homology-directed repair; bp, base pairs; G1 and G2, first and second generations, respectively.

**Figure S17.**
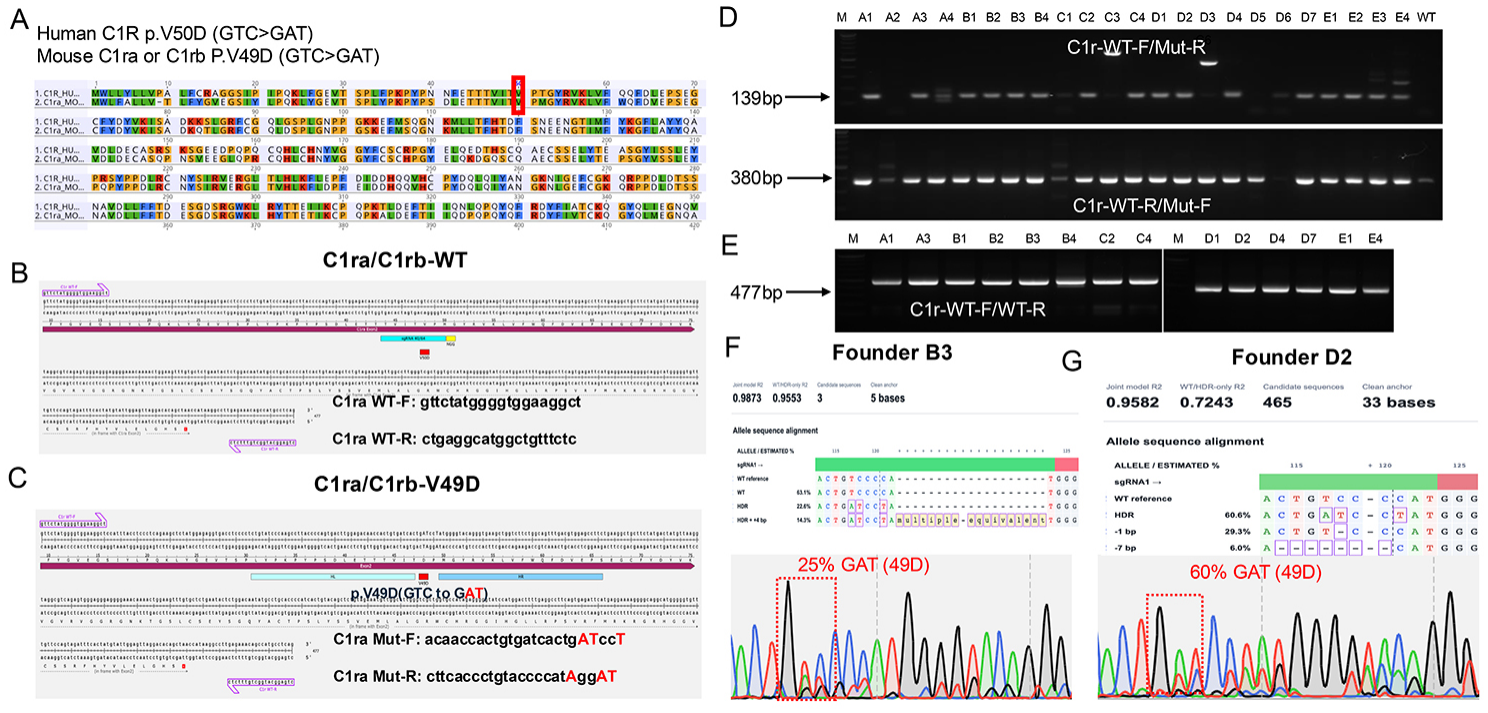
Generation and genetic validation of the periodontal Ehlers–Danlos syndrome-associated *C1ra* V49D mouse line. (A) Human C1R and mouse C1r protein sequence comparison identifying the orthologous valine residues corresponding to the human p.Val50Asp and mouse p.Val49Asp variants. (B,C) Wild-type and engineered genomic sequences showing the targeted valine-to-aspartate substitution and genotyping primer locations. (D) Allele-specific polymerase chain reaction (PCR) screening of founders using expected products of 139 and 380 bp. (E) Amplification of the targeted genomic region, generating a 477-bp product for sequence validation. (F,G) Sanger sequencing chromatograms of founders B3 and D2, together with additional editing-associated insertion or deletion events. WT, wild type; Mut, mutant-specific; M, DNA size marker; F, forward primer; R, reverse primer; HDR, homology-directed repair; bp, base pairs.

**Figure S18.**
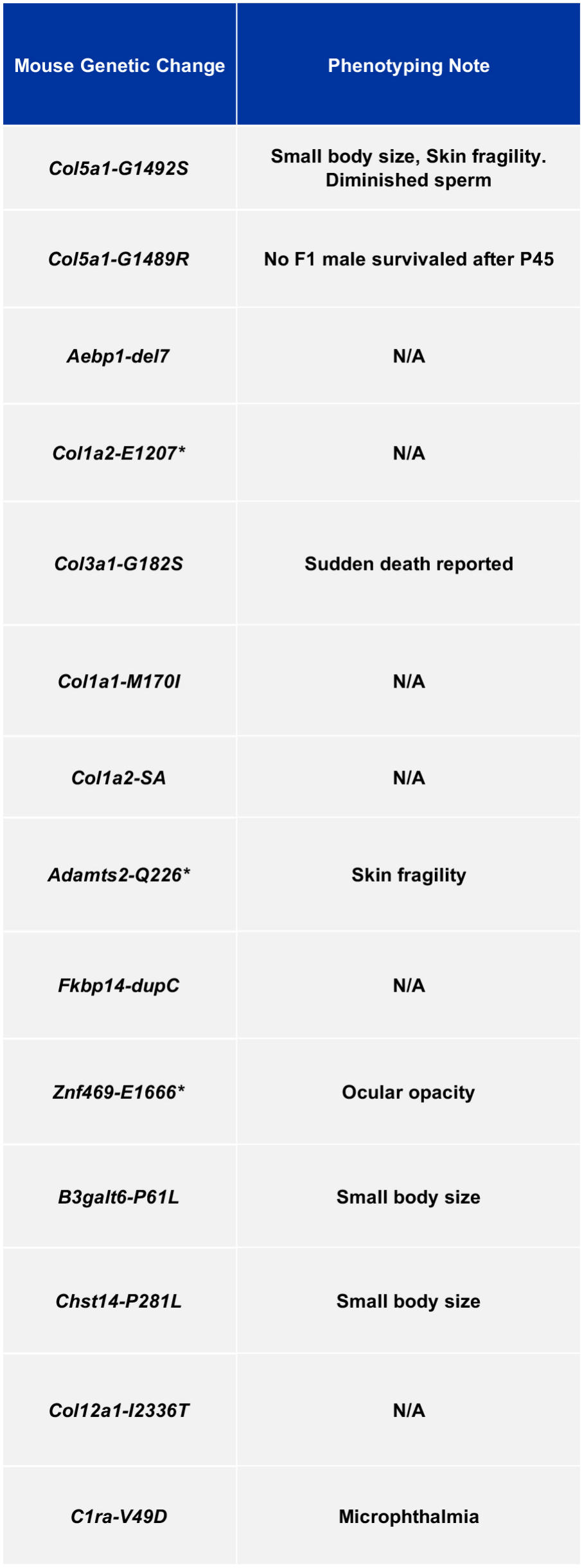
Preliminary phenotypic observations in genetically engineered Ehlers–Danlos syndrome mouse models. Macroscopic abnormalities observed during the generation, breeding and maintenance of patient-variant mouse lines are summarized. Observations included reduced body size, skin fragility, diminished sperm recovery, premature mortality, ocular opacity and microphthalmia. These observations were documented during routine colony maintenance rather than through systematic phenotypic characterization and are provided to inform future investigations. The absence of a recorded phenotype does not indicate the absence of disease-associated abnormalities. F1, first filial generation; P45, postnatal day 45; N/A, no phenotypic observation recorded; SA, splice acceptor; *, premature termination codon.

**Figure S19.**
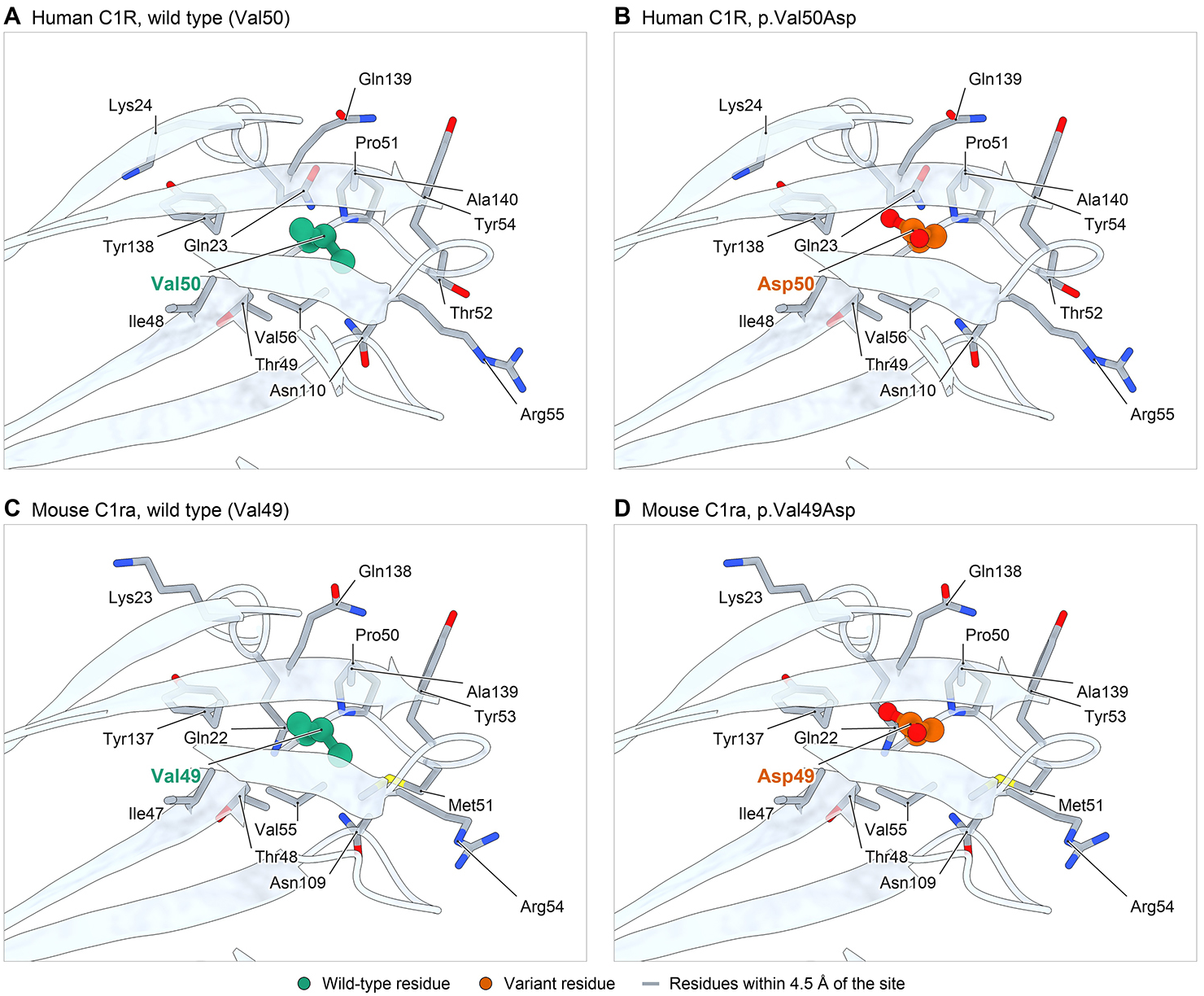
Comparative structural modeling of human C1R p.Val50Asp and mouse C1ra p.Val49Asp variants associated with periodontal Ehlers–Danlos syndrome. (A,B) Predicted local structural environments of wild-type human C1R and the disease-associated p.Val50Asp variant, respectively. (C,D) Corresponding structural environments of wild-type mouse C1ra and the engineered p.Val49Asp variant, respectively. Substitution of a hydrophobic valine with a negatively charged aspartate introduces a polar side chain into a predominantly hydrophobic region of the CUB1 domain, potentially altering local packing and protein stability. FoldX analysis predicted an unfavorable change in folding free energy of +4.56 kcal/mol for the human variant, whereas PyRosetta analyses yielded unfavorable energetic scores for both human and mouse variants. Wild-type and substituted residues are highlighted in green and orange, respectively. Neighboring residues within 4.5 Å of the targeted site are shown as gray sticks.

**Figure S20.**
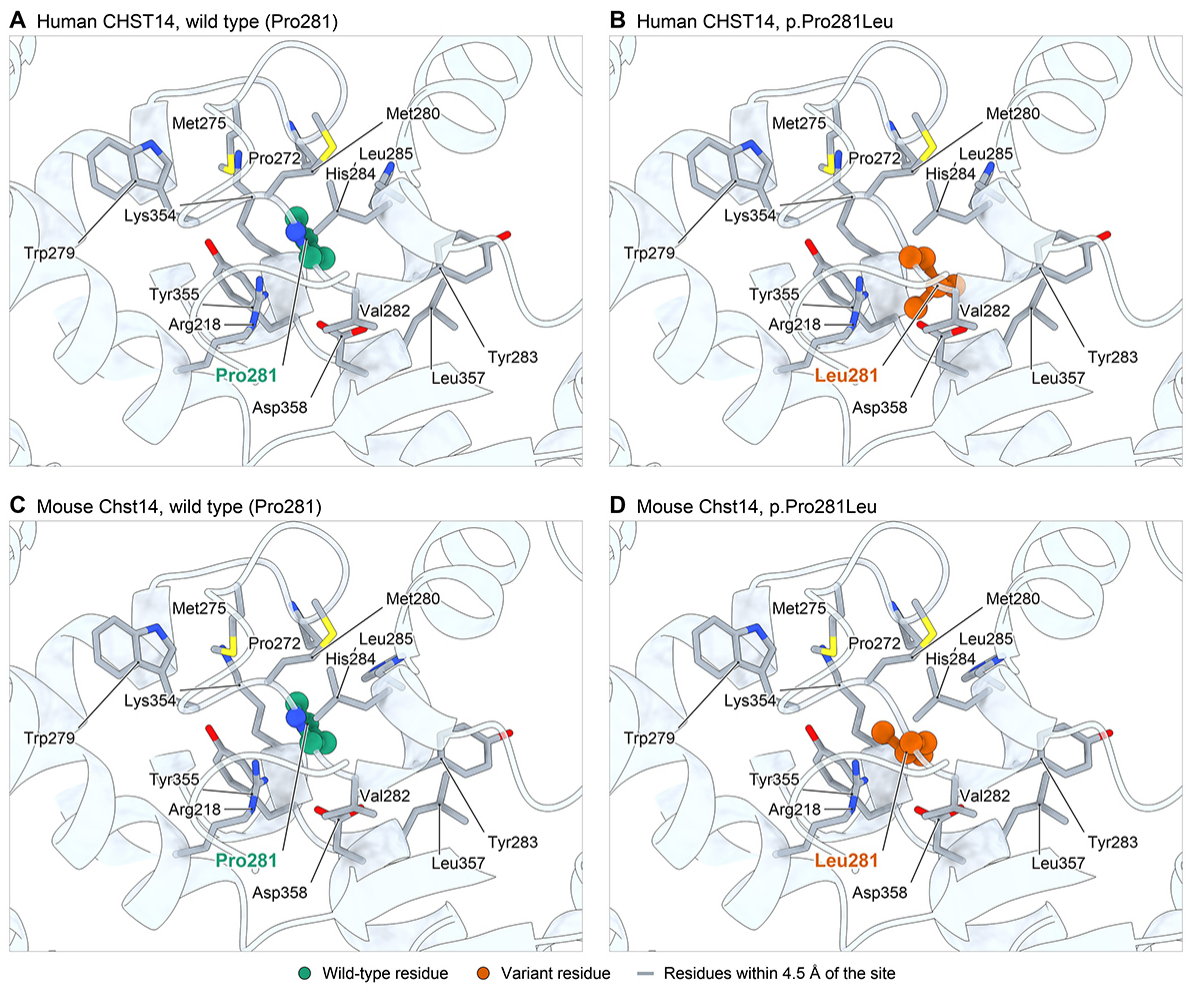
Comparative structural modeling of human and mouse CHST14 p.Pro281Leu variants associated with musculocontractural Ehlers–Danlos syndrome. (A,B) Predicted local structural environments of wild-type human CHST14 and the disease-associated p.Pro281Leu variant, respectively. (C,D) Corresponding structural environments of wild-type mouse Chst14 and the engineered p.Pro281Leu variant, respectively. Replacement of the conformationally restricted proline with leucine is predicted to alter local residue packing within a conserved region of the protein adjacent to the binding site for the sulfate donor 3′-phosphoadenosine-5′-phosphosulfate. FoldX calculations predicted unfavorable changes in folding free energy of +5.47 and +4.48 kcal/mol for the human and mouse variants, respectively, consistent with predicted structural destabilization in both species. Wild-type and substituted residues are highlighted in green and orange, respectively. Neighboring residues within 4.5 Å of the targeted site are shown as gray sticks.

**Figure S21.**
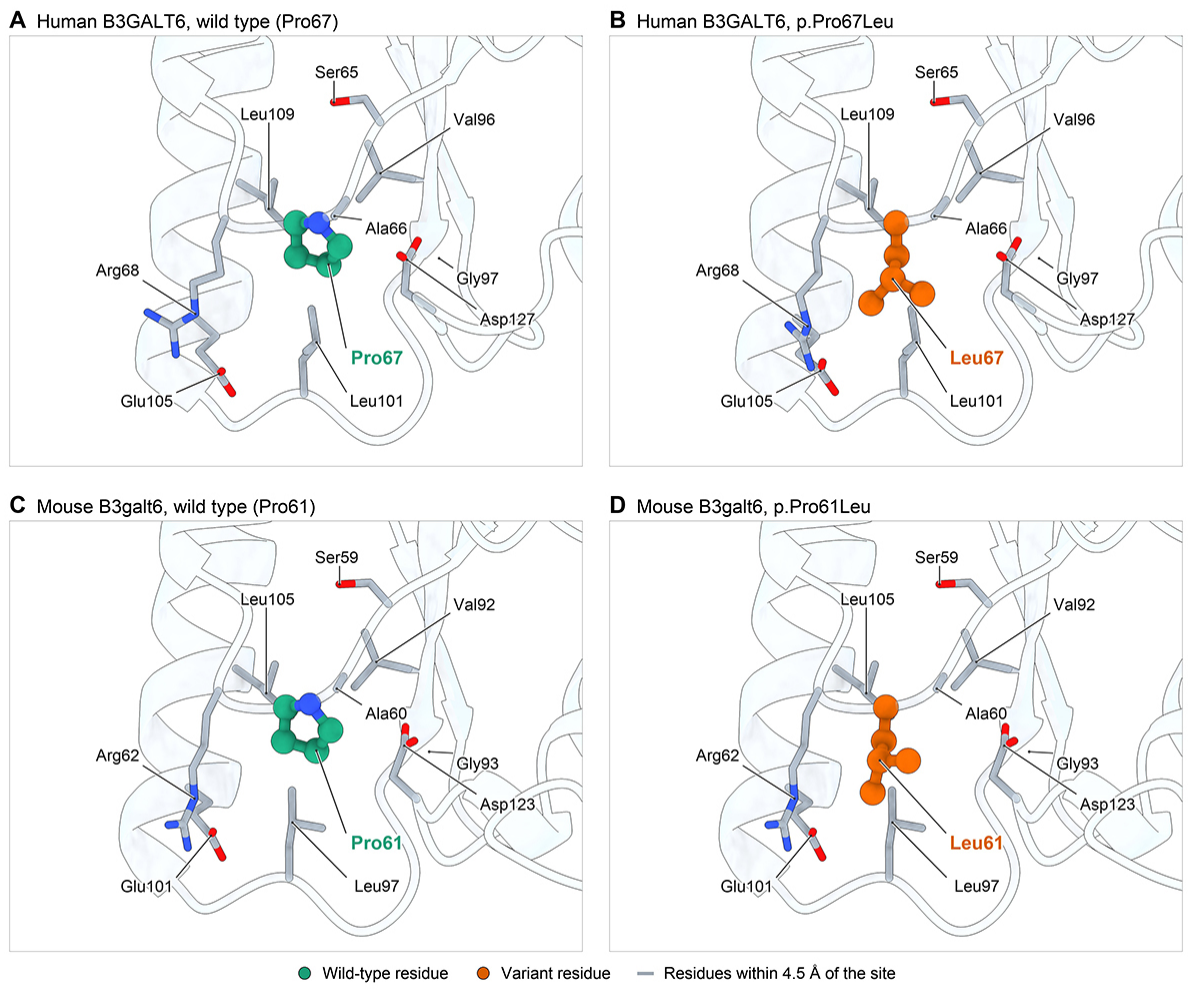
Comparative structural modeling of human B3GALT6 p.Pro67Leu and mouse B3galt6 p.Pro61Leu variants associated with spondylodysplastic Ehlers–Danlos syndrome. (A,B) Predicted local structural environments of wild-type human B3GALT6 and the disease-associated p.Pro67Leu variant, respectively. (C,D) Corresponding structural environments of wild-type mouse B3galt6 and the engineered p.Pro61Leu variant, respectively. Replacement of proline with leucine alters side-chain geometry within a conserved local structural environment, potentially affecting residue packing and conformational stability. FoldX calculations predicted unfavorable changes in folding free energy of +1.86 and +2.17 kcal/mol for the human and mouse variants, respectively. Wild-type and substituted residues are highlighted in green and orange, respectively. Neighboring residues within 4.5 Å of the targeted site are shown as gray sticks.

**Figure S22.**
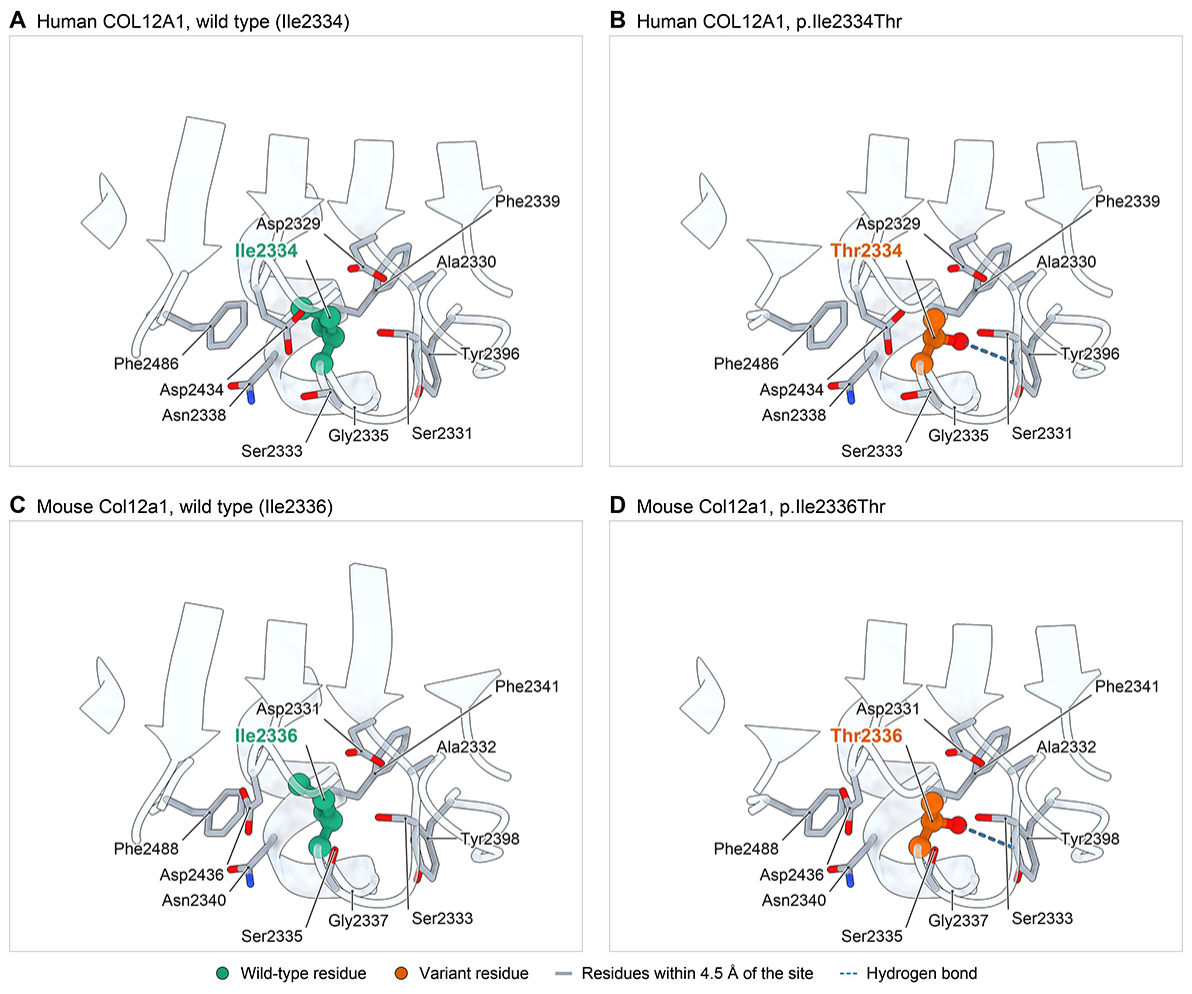
Comparative structural modeling of human COL12A1 p.Ile2334Thr and mouse Col12a1 p.Ile2336Thr variants associated with myopathic Ehlers–Danlos syndrome. (A,B) Predicted local structural environments of wild-type human COL12A1 and the disease-associated p.Ile2334Thr variant, respectively. (C,D) Corresponding structural environments of wild-type mouse Col12a1 and the engineered p.Ile2336Thr variant, respectively. Substitution of hydrophobic isoleucine with polar threonine within the fourth von Willebrand factor A domain is predicted to alter local residue packing and hydrogen-bonding interactions. FoldX calculations predicted unfavorable changes in folding free energy of +1.41 and +1.35 kcal/mol for the human and mouse variants, respectively, indicating comparable predicted effects on structural stability. Wild-type and substituted residues are highlighted in green and orange, respectively. Neighboring residues within 4.5 Å of the targeted site are shown as gray sticks, and predicted hydrogen bonds are indicated by blue dashed lines.

## References

1. Malfait, F., Francomano, C., Byers, P., Belmont, J., Berglund, B., Black, J., Bloom, L., Bowen, J.M., Brady, A.F., Burrows, N.P., et al. (2017). The 2017 international classification of the Ehlers-Danlos syndromes. Am J Med Genet C Semin Med Genet 175, 8–26. 10.1002/ajmg.c.31552.

2. Blackburn, P.R., Xu, Z., Tumelty, K.E., Zhao, R.W., Monis, W.J., Harris, K.G., Gass, J.M., Cousin, M.A., Boczek, N.J., Mitkov, M.V., et al. (2018). Bi-allelic Alterations in AEBP1 Lead to Defective Collagen Assembly and Connective Tissue Structure Resulting in a Variant of Ehlers-Danlos Syndrome. Am J Hum Genet 102, 696–705. 10.1016/j.ajhg.2018.02.018.

3. Daylor, V., Griggs, M., Weintraub, A., Byrd, R., Petrucci, T., Huff, M., Byerly, K., Fenner, R., Severance, S., Griggs, C., et al. (2025). Defining the Chronic Complexities of hEDS and HSD: A Global Survey of Diagnostic Challenges, Life-Long Comorbidities, and Unmet Needs. J Clin Med 14. 10.3390/jcm14165636.

4. Gensemer, C., Burks, R., Kautz, S., Judge, D.P., Lavallee, M., and Norris, R.A. (2020). Hypermobile Ehlers-Danlos syndromes: Complex phenotypes, challenging diagnoses, and poorly understood causes. Dev Dyn. 10.1002/dvdy.220.

5. Gensemer, C., Petrucci, T., Beck, T., Daylor, V., Griggs, M., Griggs, C., Weintraub, A., Byerly, K., Guo, L., Morningstar, J., et al. (2025). KLK15 alters connective tissues in hypermobile Ehlers-Danlos syndrome. iScience 28, 113343. 10.1016/j.isci.2025.113343.

6. Landrum, M.J., Chitipiralla, S., Kaur, K., Brown, G., Chen, C., Hart, J., Hoffman, D., Jang, W., Liu, C., Maddipatla, Z., et al. (2025). ClinVar: updates to support classifications of both germline and somatic variants. Nucleic Acids Res 53, D1313–D1321. 10.1093/nar/gkae1090.

7. Schymkowitz, J., Borg, J., Stricher, F., Nys, R., Rousseau, F., and Serrano, L. (2005). The FoldX web server: an online force field. Nucleic Acids Res 33, W382–388. 10.1093/nar/gki387.

8. Chaudhury, S., Lyskov, S., and Gray, J.J. (2010). PyRosetta: a script-based interface for implementing molecular modeling algorithms using Rosetta. Bioinformatics 26, 689–691. 10.1093/bioinformatics/btq007.

9. Gahlawat, S., Siess, J., Losada, N., Timm, J., Nanda, V., and Shreiber, D.I. (2025). Impact of vascular Ehlers-Danlos Syndrome-associated Gly substitutions on structure, function, and mechanics using bacterial collagen. Matrix Biol 135, 87–98. 10.1016/j.matbio.2024.12.002.

10. Persikov, A.V., Pillitteri, R.J., Amin, P., Schwarze, U., Byers, P.H., and Brodsky, B. (2004). Stability related bias in residues replacing glycines within the collagen triple helix (Gly-Xaa-Yaa) in inherited connective tissue disorders. Hum Mutat 24, 330–337. 10.1002/humu.20091.

11. Shoulders, M.D., and Raines, R.T. (2009). Collagen structure and stability. Annu Rev Biochem 78, 929–958. 10.1146/annurev.biochem.77.032207.120833.

12. Kurosaki, T., Popp, M.W., and Maquat, L.E. (2019). Quality and quantity control of gene expression by nonsense-mediated mRNA decay. Nat Rev Mol Cell Biol 20, 406–420. 10.1038/s41580-019-0126-2.

13. Brady, A.F., Demirdas, S., Fournel-Gigleux, S., Ghali, N., Giunta, C., Kapferer-Seebacher, I., Kosho, T., Mendoza-Londono, R., Pope, M.F., Rohrbach, M., et al. (2017). The Ehlers-Danlos syndromes, rare types. Am J Med Genet C Semin Med Genet 175, 70–115. 10.1002/ajmg.c.31550.

14. Martin-Martin, M., Cortes-Martin, J., Tovar-Galvez, M.I., Sanchez-Garcia, J.C., Diaz-Rodriguez, L., and Rodriguez-Blanque, R. (2022). Ehlers-Danlos Syndrome Type Arthrochalasia: A Systematic Review. Int J Environ Res Public Health 19. 10.3390/ijerph19031870.

15. Malfait, F., Castori, M., Francomano, C.A., Giunta, C., Kosho, T., and Byers, P.H. (2020). The Ehlers-Danlos syndromes. Nat Rev Dis Primers 6, 64. 10.1038/s41572-020-0194-9.

16. Agca, Y., Amos-Landgraf, J., Araiza, R., Brennan, J., Carlson, C., Ciavatta, D., Clary, D., Franklin, C., Korf, I., Lutz, C., et al. (2024). The mutant mouse resource and research center (MMRRC) consortium: the US-based public mouse repository system. Mamm Genome 35, 524–536. 10.1007/s00335-024-10070-3.

17. Amos-Landgraf, J., Franklin, C., Godfrey, V., Grieder, F., Grimsrud, K., Korf, I., Lutz, C., Magnuson, T., Mirochnitchenko, O., Patel, S., et al. (2022). The Mutant Mouse Resource and Research Center (MMRRC): the NIH-supported National Public Repository and Distribution Archive of Mutant Mouse Models in the USA. Mamm Genome 33, 203–212. 10.1007/s00335-021-09894-0.

18. Groza, T., Gomez, F.L., Mashhadi, H.H., Munoz-Fuentes, V., Gunes, O., Wilson, R., Cacheiro, P., Frost, A., Keskivali-Bond, P., Vardal, B., et al. (2023). The International Mouse Phenotyping Consortium: comprehensive knockout phenotyping underpinning the study of human disease. Nucleic Acids Res 51, D1038–D1045. 10.1093/nar/gkac972.

19. Wilson, R., Bulbul Atac, T., Cheng, T.K., Frost, A., Gunes, O., Kan, M., Keskivali-Bond, P., Lopez Gomez, F., McLaughlin, J., Mucha, J., et al. (2026). International Mouse Phenotyping Consortium Portal: facilitating investigation of gene function and providing insights into human disease. Nucleic Acids Res 54, D1133–D1142. 10.1093/nar/gkaf1148.

20. Humphrey, J.D., Dufresne, E.R., and Schwartz, M.A. (2014). Mechanotransduction and extracellular matrix homeostasis. Nat Rev Mol Cell Biol 15, 802–812. 10.1038/nrm3896.

21. Petrucci-Nelson, T., Weintraub, A., Huff, M., Mach, E., Gensemer, C., Virgin, C., Osterhaus, M., Byerly, K., Bistran, E., Severance, S., et al. (2026). An Adamts2 Knock-In Model of Dermatosparaxis Ehlers-Danlos Syndrome Reveals Defective Collagen Maturation. Biomedicines 14. 10.3390/biomedicines14091928.

22. Chen, J., Nie, L., Lee, S., Chu, H., Tian, H., Wang, Y., He, W., Jemielita, T., Gruber, S., Song, Y., et al. (2025). Challenges and Possible Strategies to Address Them in Rare Disease Drug Development: A Statistical Perspective. Clin Pharmacol Ther 118, 62–73. 10.1002/cpt.3631.

23. Katakowski, J.A., and Lopez, J.C. (2025). Drug development for neglected ultra-rare diseases of no commercial interest: Challenges and opportunities. Drug Discov Today 30, 104346. 10.1016/j.drudis.2025.104346.

24. Gensemer, C., Daylor, V., Nix, J., Norris, R.A., and Patel, S. (2024). Co-occurrence of tethered cord syndrome and cervical spine instability in hypermobile Ehlers-Danlos syndrome. Front Neurol 15, 1441866. 10.3389/fneur.2024.1441866.

25. Griggs, M., Daylor, V., Petrucci, T., Weintraub, A., Huff, M., Willey, S., Byerly, K., Loizzi, B., Morningstar, J., Ball, L.E., et al. (2025). Proteomic discoveries in hypermobile Ehlers-Danlos syndrome reveal insights into disease pathophysiology. Immunohorizons 9. 10.1093/immhor/vlaf044.

26. Petrucci, T., Barclay, S.J., Gensemer, C., Morningstar, J., Daylor, V., Byerly, K., Bistran, E., Griggs, M., Elliot, J.M., Kelechi, T., et al. (2024). Phenotypic Clusters and Multimorbidity in Hypermobile Ehlers-Danlos Syndrome. Mayo Clin Proc Innov Qual Outcomes 8, 253–262. 10.1016/j.mayocpiqo.2024.04.001.

27. Doyle, A.D., Nazari, S.S., and Yamada, K.M. (2022). Cell-extracellular matrix dynamics. Phys Biol 19. 10.1088/1478-3975/ac4390.

28. Fenner, R., Norris, R.A., and Maitland, A. (2026). Environmental exposures, epithelial barrier dysfunction, and the evolving landscape of allergic disorders and asthma. Curr Opin Allergy Clin Immunol 26, 29–36. 10.1097/ACI.0000000000001136.

29. Sundberg, J.P., and Schofield, P.N. (2010). Commentary: mouse genetic nomenclature. Standardization of strain, gene, and protein symbols. Vet Pathol 47, 1100–1104. 10.1177/0300985810374837.

30. Haeussler, M., Schonig, K., Eckert, H., Eschstruth, A., Mianne, J., Renaud, J.B., Schneider-Maunoury, S., Shkumatava, A., Teboul, L., Kent, J., et al. (2016). Evaluation of off-target and on-target scoring algorithms and integration into the guide RNA selection tool CRISPOR. Genome Biol 17, 148. 10.1186/s13059-016-1012-2.

31. Hong, C., Cheng, W., Li, Z., Deng, J., Li, Y., Zang, Y., and Gao, H. (2026). UniSplicer: A deep-learning framework for accurate splice-site prediction and splice-altering mutation detection across diverse taxa. Plant Commun 7, 101686. 10.1016/j.xplc.2025.101686.

32. Chen, S., Lee, B., Lee, A.Y., Modzelewski, A.J., and He, L. (2016). Highly Efficient Mouse Genome Editing by CRISPR Ribonucleoprotein Electroporation of Zygotes. J Biol Chem 291, 14457–14467. 10.1074/jbc.M116.733154.

33. Hashimoto, M., Yamashita, Y., and Takemoto, T. (2016). Electroporation of Cas9 protein/sgRNA into early pronuclear zygotes generates non-mosaic mutants in the mouse. Dev Biol 418, 1–9. 10.1016/j.ydbio.2016.07.017.

34. Qin, W., Dion, S.L., Kutny, P.M., Zhang, Y., Cheng, A.W., Jillette, N.L., Malhotra, A., Geurts, A.M., Chen, Y.G., and Wang, H. (2015). Efficient CRISPR/Cas9-Mediated Genome Editing in Mice by Zygote Electroporation of Nuclease. Genetics 200, 423–430. 10.1534/genetics.115.176594.

35. Lee, N.E., Ha, D.I., Ko, J.H., and Kim, Y.S. (2021). One-step genotyping method in CRISPR based on short inner primer-assisted, tetra primer-paired amplifications. Mol Cell Probes 55, 101675. 10.1016/j.mcp.2020.101675.

36. Untergasser, A., Cutcutache, I., Koressaar, T., Ye, J., Faircloth, B.C., Remm, M., and Rozen, S.G. (2012). Primer3--new capabilities and interfaces. Nucleic Acids Res 40, e115. 10.1093/nar/gks596.

37. Bloh, K., Kanchana, R., Bialk, P., Banas, K., Zhang, Z., Yoo, B.C., and Kmiec, E.B. (2021). Deconvolution of Complex DNA Repair (DECODR): Establishing a Novel Deconvolution Algorithm for Comprehensive Analysis of CRISPR-Edited Sanger Sequencing Data. CRISPR J 4, 120–131. 10.1089/crispr.2020.0022.

38. Conant, D., Hsiau, T., Rossi, N., Oki, J., Maures, T., Waite, K., Yang, J., Joshi, S., Kelso, R., Holden, K., et al. (2022). Inference of CRISPR Edits from Sanger Trace Data. CRISPR J 5, 123–130. 10.1089/crispr.2021.0113.

39. Takeo, T., Nakao, S., Nakagawa, Y., Sztein, J.M., and Nakagata, N. (2020). Cryopreservation of mouse resources. Lab Anim Res 36, 33. 10.1186/s42826-020-00066-w.

40. Takeo, T., Sztein, J., and Nakagata, N. (2019). The CARD Method for Mouse Sperm Cryopreservation and In Vitro Fertilization Using Frozen-Thawed Sperm. Methods Mol Biol 1874, 243–256. 10.1007/978-1-4939-8831-0_14.

41. Jumper, J., Evans, R., Pritzel, A., Green, T., Figurnov, M., Ronneberger, O., Tunyasuvunakool, K., Bates, R., Zidek, A., Potapenko, A., et al. (2021). Highly accurate protein structure prediction with AlphaFold. Nature 596, 583–589. 10.1038/s41586-021-03819-2.

